# A Pan-Prokaryotic and Viral +1 Overprinted Gene Family Inside Full-Length C5-Cytosine DNA Methyltransferases Explains the Origin of Split-Subunit Methyltransferases

**DOI:** 10.64898/2026.12.16.774487

**Authors:** Pratik Koppikar

## Abstract

Overprinting, a phenomenon in which proteins can be translated from alternative open reading frames (ORFs) that overlap with existing genes, is unusual in nature. One notable case of overprinting involves the bacterial C5-cytosine DNA methyltransferases M.EcoHK31I and M.EaeI, treated for over three decades as unusual two-subunit enzymes in which the essential Motif IX sits on an overlapping +1 polypeptide. We scan thousands of prokaryotic and phage genomes, finding that this +1 overlapping subunit instead belongs to a widespread, largely unannotated overprinted gene family predominantly embedded inside full-length, Motif-IX-intact C5-methyltransferases. Automated annotation filters have repeatedly purged this family from databases: most UniProtKB matches have been deleted, and the domain lacks experimental structural classifications. We confirm purifying selection acting specifically on the +1 reading frame through four orthogonal tests, and we use outgroup-rooted phylogenies and topology tests to establish that intact dual-coding preceded both derived single-chain C-terminal fusions and split-Motif-IX enzymes. We use co-folding to show that the unlinked +1 polypeptide docks onto the Motif VIII–TRD–Motif IX collar through a conserved Motif IX arginine-to-aromatic contact shared across all three architectures. This pre-existing *trans* clamp likely explains how the split-subunit and fused architecture methyltransferases could have evolved without non-functional intermediates.

**Graphical Abstract:** Ancestral full-length, Motif-IX-intact C5-cytosine methyltransferases across bacteria, archaea, and bacteriophages carry an unannotated +1 overprinted CSLSDILE/KYFLS gene (Arch 1) predicted to dock in *trans* at a conserved 3.7–4.0 Å Motif IX R1 to KYFLS F/Y interface. Two independent derived lineages converted this pre-existing *trans* contact into either an intra-*β* contact via Motif IX handoff (Arch 2: M.EcoHK31I, M.EaeI) or an intra-chain *cis* contact via C-terminal fusion (Arch 3).

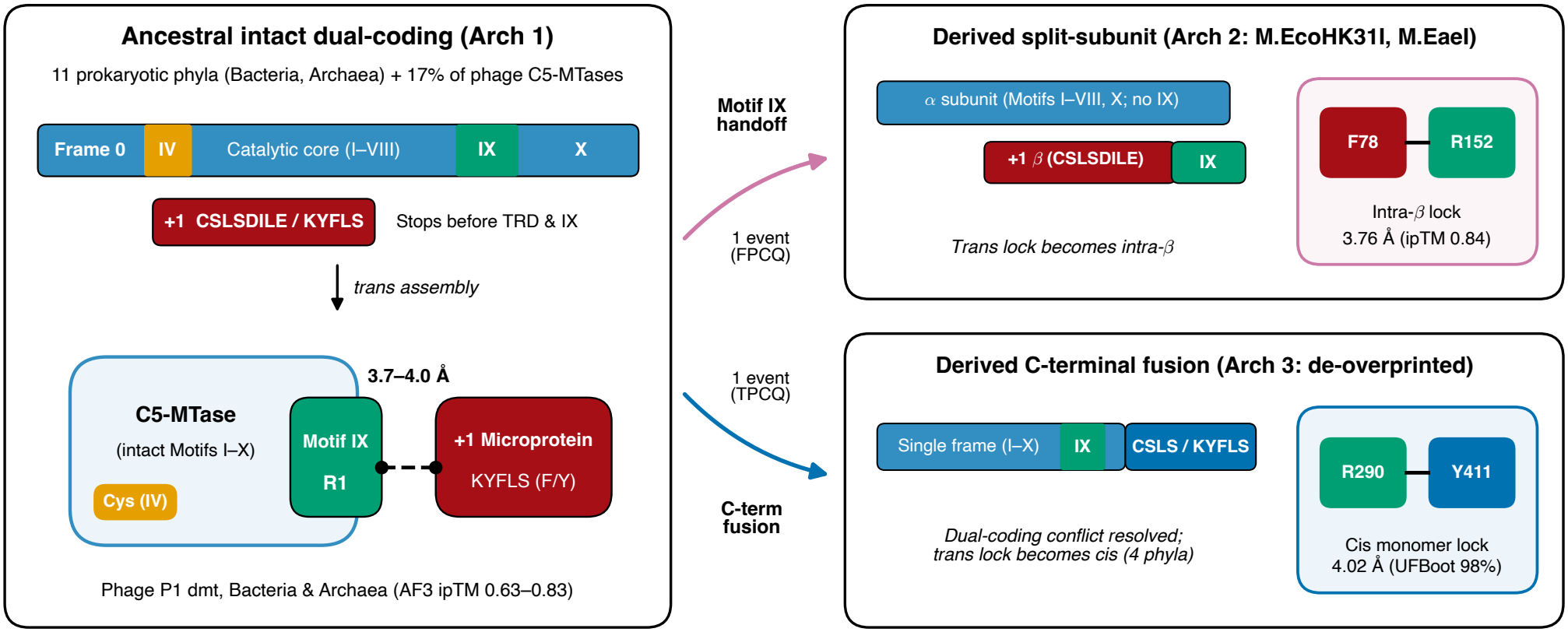

## 1. Introduction

Overlapping genes, in which a single segment of DNA encodes two distinct proteins in different reading frames, were first discovered in the compact single-stranded DNA bacteriophage *ϕ*X174 nearly five decades ago^1^ and are now recognized as major engines of genetic novelty across viruses^2–5^. Because every nucleotide in a dual-coding interval is constrained simultaneously by two amino-acid sequences, such “overprinted” genes evolve under unusually tight sequence constraints, often encoding small, rapidly adapting regulatory or accessory polypeptides^4,6^. Although ribosome profiling and evolutionary selection scans have begun to uncover translated overlapping genes in bacterial chromosomes as well^7–11^, prokaryotic and phage genome annotation pipelines—including Prodigal and RefSeq/UniProt automated curation rules—explicitly penalize or suppress open reading frames (ORFs) nested inside longer conserved coding sequences^12,13^. As a result, deeply conserved overlapping genes embedded within well-known bacterial or viral enzymes are systematically filtered out of modern sequence databases.

Prokaryotic DNA (cytosine-5) methyltransferases (C5-MTases) are among the most thoroughly characterized enzyme families in molecular biology^14–17^. Found throughout restriction-modification systems and as “orphan” epigenetic regulators in bacterial chromosomes and bacteriophages^17,18^, C5-MTases transfer a methyl group from S-adenosyl-L-methionine (SAM) to the C5 carbon of cytosine by flipping the target base completely out of the DNA double helix^19,20^. Despite extensive sequence divergence, nearly all C5-MTases share ten conserved sequence motifs (Motifs I through X) in a canonical order: Motifs I through VIII form the catalytic core (including the Motif IV PCQ active-site cysteine), a variable target recognition domain (TRD) determines DNA sequence specificity, and Motifs IX and X fold back onto the catalytic lobe to stabilize the TRD and organize the C-terminal collar^14,15,19,20^.

Since 1995, one well-studied exception to this single-polypeptide blueprint has dominated the biochemical literature: the *Escherichia coli* HK31 methyltransferase M.EcoHK31I and its close homolog M.EaeI from *Enterobacter* (*Klebsiella*) *aerogenes*^21–23^. Lee, Shaw, and colleagues demonstrated that M.EcoHK31I requires two polypeptides for activity: a 309-amino-acid *α* subunit carrying Motifs I–VIII and X, and a 176-amino-acid *β* subunit encoded in the +1 overlapping reading frame of the *α* gene that supplies the missing Motif IX in *trans*^21,22^. Subsequent biochemical dissection by Fung, Mak, Shaw, and colleagues showed that *α* alone forms non-productive aggregates with DNA, that *β* binds *α* tightly (*K*_*d*_ = 56.4 nM) to restore proper DNA engagement, and that deleting 41 residues from the N-terminus of *β* (ΔN41) reduces activity 16-fold while deleting 42 residues (ΔN42) abolishes detectable methylation activity and truncating to residue 46 (ΔN46) increases *K*_*d*_ roughly 95-fold^24–26^. This natural split architecture later inspired engineered split C5-MTases for targeted epigenome editing^26^. Scattered subsequent genome annotations noted BLAST similarity to M.EcoHK31I *α* and *β* in a conjugative transposon (*Tn5252*)^27^ and in the temperate *Streptococcus pneumoniae* bacteriophage MM1 (*orf13*/*orf14*)^28^, yet those loci were interpreted simply as additional two-subunit M.EcoHK31I-like enzymes without auditing whether Motif IX remained intact in Frame 0. Consequently, two questions have remained unanswered for thirty years: how could an enzyme split an essential conserved motif onto an out-of-frame polypeptide without passing through an inactive intermediate, and why did the *β* subunit already possess a dedicated, high-affinity N-terminal subunit-interaction domain separate from Motif IX?

Here, we resolve both questions by showing that the N-terminal interaction domain of M.EcoHK31I and M.EaeI *β* is one branch of a pan-prokaryotic and viral +1 overprinted gene family residing inside full-length, Motif-IX-intact C5-MTases. This family includes both phage MM1 *orf13*/*orf14* and the canonical *dmt* methyltransferase of bacteriophage P1. Combining genomic surveys across GTDB R232 and INPHARED bacteriophages, composition-corrected synonymous-site selection statistics, outgroup-rooted maximum-likelihood phylogenetics, and AlphaFold 3 *trans* co-folding, we reconstruct the evolutionary sequence linking intact dual-coding enzymes, split-subunit methyltransferases, and single-chain C-terminal fusions, and we provide a directly testable experimental blueprint in bacteriophage P1.

## 2. Results

### 2.1 A conserved +1 reading frame spans intact C5-methyltransferases across prokaryotes and phages

To search systematically for unannotated dual-coding genes without relying on existing gene calls, we screened 2,339 high-quality representative bacterial and archaeal genomes from GTDB R232^29^—one representative per bacterial order or archaeal family—for extended, stop-free alternate-frame ORFs nested inside conserved protein-coding genes. This screen uncovered a recurring, deeply conserved +1 reading frame spanning Motifs IV through VIII inside C5-cytosine DNA methyltransferases. Expanding the search across all 2,339 genomes by six-frame profile homology against both the newly identified +1 polypeptides and the N-terminal domain of M.EaeI *β* (UniProt O52510) recovered 45 verified loci across 41 unique genomes and 13 prokaryotic phyla: 11 bacterial phyla and two DPANN archaeal phyla, *Nanobdellota* and *Aenigmatarchaeota* (Fig. 1A,B; Supplementary Table S1).

**Figure 1.**
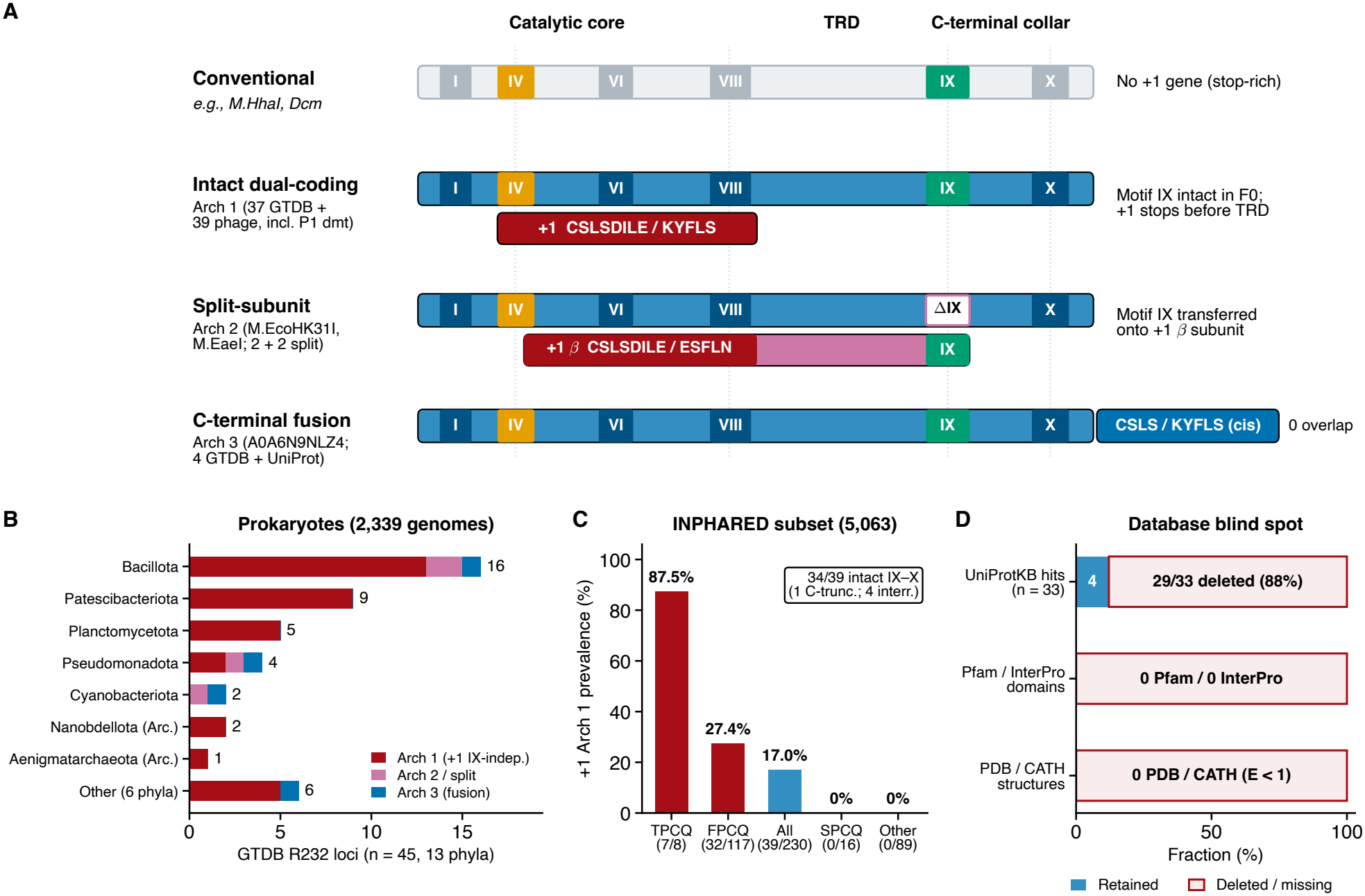
Three genomic architectures, taxonomic breadth, and database erasure of the CSLSDILE/KYFLS C5-methyltransferase family. **A**, Domain and reading-frame alignment of conventional C5-MTases (top) against the three architectures carrying the CSLSDILE/KYFLS domain: intact dual-coding (Arch 1, Motif IX retained in Frame 0 while the +1 gene terminates before the TRD), split-subunit (Arch 2, M.EcoHK31I and M.EaeI, with Motif IX transferred onto the +1 *β* subunit), and in-frame C-terminal fusion (Arch 3, A0A6N9NLZ4-type single-chain enzymes with zero reading-frame overlap). **B**, Distribution of all 45 verified GTDB R232 loci across 13 prokaryotic phyla (11 bacterial and 2 DPANN archaeal), stacked by architecture. **C**, Prevalence of +1 Arch 1 loci across all 230 C5-MTases in a 5,063-genome INPHARED bacteriophage subset, stratified by Motif IV catalytic class; 35 of 39 phage hits sit inside continuous Motif-IX-intact Frame-0 C5-MTases (34 also retaining canonical Motif X and 1, DQ466086, truncated 24 aa before Motif X) and 4 inside interrupted Frame-0 loci, with zero Arch 2 or Arch 3 loci. **D**, Database erasure and annotation blind spots across audited UniProtKB matches among top MMseqs2 UniRef100 hits (*n* = 33), Pfam/InterPro, and experimental structure databases (PDB100 and CATH50 via Foldseek).

Classifying every GTDB locus by reading frame and Motif IX position revealed three major genomic architectures and zero standalone copies outside C5-MTases (0/2,339 genomes; Fig. 1A,B). First, 37 of the 45 prokaryotic loci (82.2%, or 90.2% of the 41 overprinted loci) represent a Motif-IX-independent dual-coding architecture we designate Arch 1. In Arch 1, the embedded stop-free +1 ORF spans 134–279 codons across GTDB genomes (median 167 codons; 141–172 codons in phages) across Motifs IV–VIII and terminates immediately after a conserved C-terminal core motif— CSLSDILE followed by [K/R][Y/F][F/Y]LS, hereafter CSLSDILE/KYFLS—without ever encoding Motif IX. Of these 37 Arch 1 loci, 35 sit inside continuous, full-length Frame-0 C5-MTases carrying intact Motifs I–X across four catalytic Motif IV variants (FPCQ, TPCQ, SPCQ, and three *Bacillota* SPCT enzymes), while two sit inside frameshift- or contig-interrupted Motif-IX-intact FPCQ hosts (Supplementary Table S1). Across GTDB, Arch 1 is most frequent in *Bacillota* (13 loci), *Patescibacteriota* (9), and *Planctomycetota* (5), and also occurs in *Pseudomonadota* (2), *Nanobdellota* (2), *Aenigmatarchaeota* (1), and five additional bacterial phyla (Fig. 1B; Supplementary Table S1).

The remaining eight GTDB loci divide equally between split-frame and de-overprinted architectures. Four loci (8.9%) carry Motif IX on the +1 polypeptide: two (one *Thiotrichales* gammaproteobacterium and one *Cyanobacteriota* genome) exhibit the canonical M.EcoHK31I/M.EaeI Arch 2 layout, in which Motif X remains in Frame 0 while Motif IX moves onto Frame +1. The other two are paralogous SPCQ loci in a single *Bacillota* genome (GCA_035934735.1) where Frame 0 terminates after Motif VIII (223–224 aa) and Frame +1 runs continuously (476–477 aa) across CSLSDILE/KYFLS, the TRD, Motif IX, and Motif X, matching the split arrangement of UniProt A0A136WGJ0. Finally, four loci (8.9%) spanning four bacterial phyla—*Bacteroidota, Pseudomonadota, Cyanobacteriota*, and *Bacillota*—display a previously unrecognized de-overprinted architecture (Arch 3). These encode a single continuous Frame-0 polypeptide carrying intact Motifs I–X followed by a homologous CSLSDILE/KYFLS domain fused in-frame at the C-terminus (typified by *Bacteroidota* UniProt A0A6N9NLZ4, 485 aa), with 3 to 5 stop codons in Frame +1 across Motifs VI–VIII and zero reading-frame overlap.

Genomic neighborhood audits (±5 flanking ORFs around all GTDB loci) revealed frequent proximity to phage integrases, terminases, and mobile-element machinery rather than restriction endonucleases alone, pointing toward bacteriophages as a major evolutionary reservoir. Scanning a 5,063-genome bacteriophage subset from INPHARED^30^ identified 230 phage-encoded C5-MTases, of which 39 (17.0%) harbor the +1 CSLSDILE/KYFLS gene (Fig. 1C; Supplementary Table S2). Stratified by Motif IV class, the +1 gene is present in 7 of 8 phage TPCQ enzymes (87.5%) and 32 of 117 phage FPCQ enzymes (27.4%), while remaining absent from phage SPCQ enzymes (0/16) and all other Motif IV variants combined (0/89; full breakdown in Supplementary Table S2). This prevalence is not an artifact of clonal sampling: dereplicating all 230 phage C5-MTases by Frame-0 catalytic-core identity retains the +1 gene in 18 of 121 clusters (14.9%) at *<* 95% identity, 15 of 109 clusters (13.8%) at *<* 90% identity, and 11 of 92 clusters (12.0%) at *<* 80% identity, with zero mixed clusters at any threshold (Supplementary Table S2).

All 39 phage hits encode the Motif-IX-independent +1 CSLSDILE/KYFLS gene, with zero Arch 2 split-Motif-IX fusions and zero Arch 3 C-terminal fusions. Thirty-five of the 39 (89.7%) reside inside continuous, Motif-IX-intact Frame-0 ORFs—27 matching our strict Motif IX consensus and 8 retaining canonical Motif X alongside a divergent Frame-0 Motif IX; 34 of these 35 also retain canonical Frame-0 Motif X (including the C5-MTase–Dam fusions), while a single locus (DQ466086) terminates 24 aa short of Motif X—whereas four terminate Frame 0 early (247–276 aa) ahead of a disrupted or downstream Motif IX–X segment (Supplementary Table S2). This INPHARED census recovers two landmark viral loci: the temperate *S. pneumoniae* phage MM1 methyltransferase (AJ302074, *orf13*/*orf14*), previously annotated by BLAST similarity to M.EcoHK31I^28^ yet shown here to be a continuous 385-aa Arch 1 enzyme with canonical Motif IX and Motif X intact in Frame 0 (Supplementary Note S1), and the well-characterized 754-aa *dmt* methyltransferase of model *Escherichia* bacteriophage P1 (GenBank AF234172; Swiss-Prot DAM_BPP1)^31–33^, which carries a completely unannotated 163-codon stop-free +1 ORF inside its N-terminal C5-MTase domain.

### 2.2 Automated annotation pipelines and protein databases systematically erase the +1 gene family

If this +1 gene occurs in roughly one-seventh of dereplicated phage C5-MTases and across 12 prokaryotic phyla (13 including Arch 3 fusions), why has it escaped systematic recognition for three decades? Querying our conserved +1 polypeptide from *Aneurinibacillales* (GCA_002355375.1) against UniRef100 with MMseqs2^34^ recovered 118 homologous entries. Auditing 33 representative non-UniParc UniProtKB accessions among the top MMseqs2 hits (Supplementary Table S3a) showed that 29 of 33 (87.9%) have been marked obsolete and deleted from UniProtKB^13^ during automated proteome cleanup (Fig. 1D). Only four active entries survive among the 33 audited accessions: the annotated M.EaeI *β* subunit (O52510), *Streptococcus* phage P0093 entry A0A286QMS3, *Paramagnetospirillum* entry M3AAZ1, and *Streptococcus canis* entry A0A3P5XT20, all four carrying zero Pfam and zero InterPro annotations.

Querying the CSLSDILE/KYFLS domain across InterPro and Pfam^35^ returned zero domain families. Likewise, searching its AlphaFold DB monomer models (AF-O52510-F1 and AF-M3AAZ1-F1)^36^ against PDB100 and CATH50 with Foldseek^37^ yielded zero experimental structural homologs (*E >* 1.0). Instead, the single top AlphaFold DB structural hit (*P* = 1.000) was the C-terminal extension of the Arch 3 in-frame fusion A0A6N9NLZ4 (485 aa), confirming that the overprinted +1 polypeptide and the C-terminal fusion domain share a previously uncharacterized fold routinely hidden by prokaryotic gene callers.

### 2.3 Synonymous-site conservation and frame-specific stop purging confirm purifying selection in frame +1

An extended stop-free ORF nested inside another gene can occasionally arise by chance in GC-rich genomes, where AT-rich stop codons (`TAA`, `TAG`, `TGA`) are rare, or as a shadow of conserved amino-acid motifs in Frame 0. To distinguish genuine dual-coding purifying selection from compositional artifacts, RNA secondary structures, or pairwise pseudoreplication, we applied four orthogonal statistical tests strictly to homology-verified intact Arch 1 loci (Fig. 2; full statistical audit in Supplementary Table S4).

**Figure 2.**
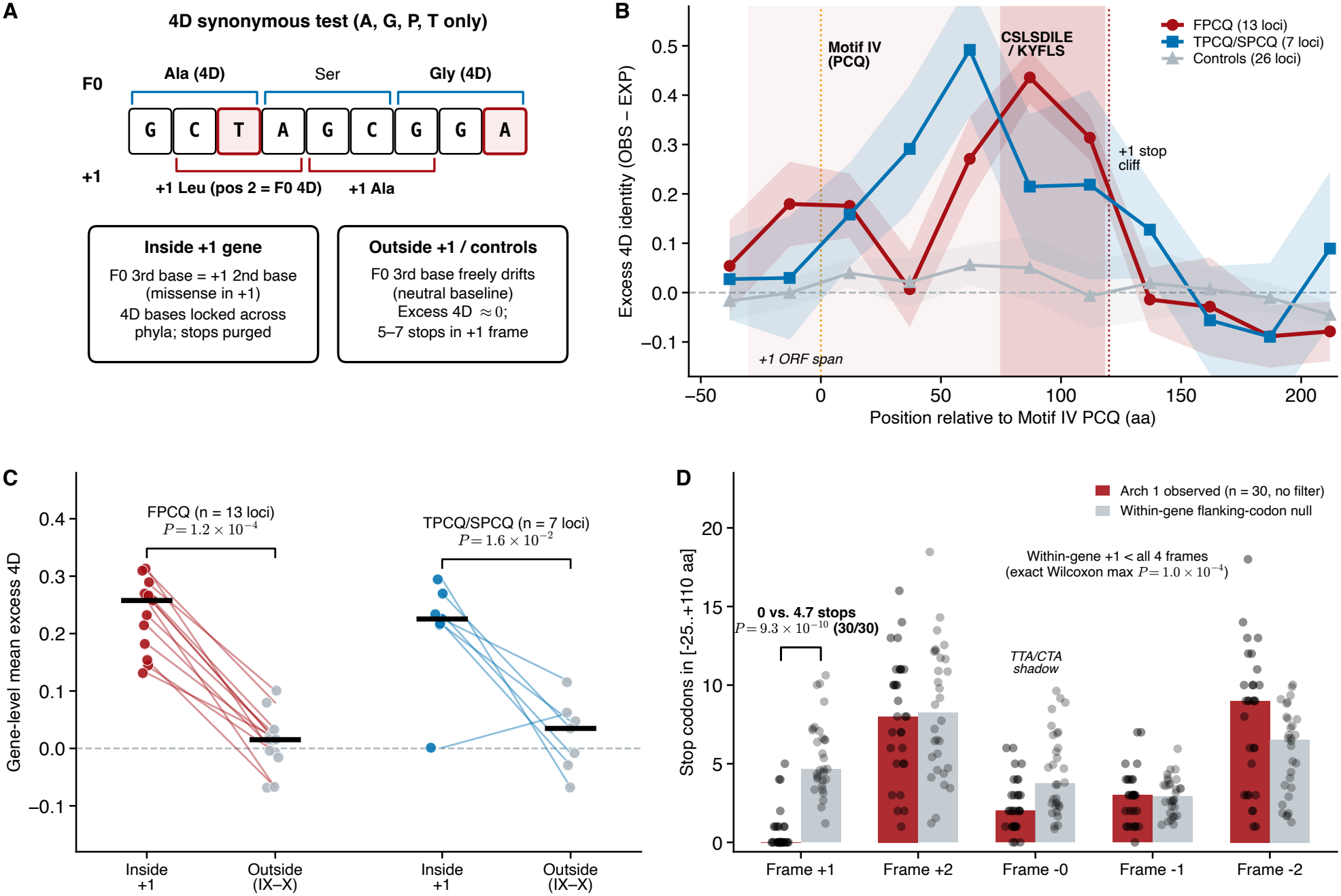
Orthogonal signatures of purifying selection acting specifically on the +1 reading frame of intact Arch 1 C5-methyltransferases. **A**, Design of the non-stop-risk fourfold degenerate (4D) synonymous-site test restricted strictly to conserved alanine (A), glycine (G), proline (P), and threonine (T) codons in Frame 0, where the third base is synonymous in Frame 0 and never creates a +1 stop codon yet forms the missense second codon position in Frame +1. **B**, Sliding-window (25-aa bins) composition-corrected excess 4D identity relative to Motif IV PCQ (position 0) for Arch 1 FPCQ (deep red, 13 loci, 51 pairs), independent Arch 1 TPCQ/SPCQ replication (blue, 7 loci, 12 pairs), and homology-negative +1-less controls (gray, 26 loci, 182 pairs); shading shows *±*1 genome-level cluster-bootstrap s.e. Excess conservation peaks over CSLSDILE/KYFLS and drops to baseline past the +1 stop codon (+120 aa in FPCQ; shifted C-terminally in TPCQ/SPCQ before collapsing at +150.. + 174 aa). **C**, Gene-level paired comparison of mean excess 4D identity inside the +1 span (*−*30 to +120 aa) versus outside in conserved C-terminal Motifs IX–X (one value per independent locus; one-sided paired Wilcoxon: FPCQ 13/13, *P* = 1.22 *×* 10^*−*4^; TPCQ/SPCQ 6/7, *P* = 1.56 *×* 10^*−*2^). **D**, Five-frame stop-codon counts within [*−*25.. + 110 aa] across all 30 canonical-PCQ intact Arch 1 genomes (no GC or stop-count filter) versus each gene’s 1,000-replicate flanking-codon synonymous null. Frame +1 collapses to 0.0 versus 4.7 expected stops (30/30 depleted; exact paired Wilcoxon one-sided *P* = 9.31 *×* 10^*−*10^; within-gene max vs. other frames *P* = 1.03 *×* 10^*−*4^), whereas Frames +2, *−*1, and *−*2 show no depletion and the Frame *−*0 drop is confined to +1-shadowing `TTA`/`CTA` codons (*P* = 9.12 *×* 10^*−*6^; `TCA` two-sided *P* = 0.97).

First, we measured Frame-0 synonymous-site conservation strictly at conserved fourfold degenerate (4D) codons for alanine, glycine, proline, and threonine (A, G, P, and T; Fig. 2A). Restricting to A/G/P/T excludes valine (`GTN`, which can create +1 stops) while probing third-base sites that are neutral in Frame 0 yet constitute the missense second codon position in Frame +1^38,39^. Expected third-base identity (EXP_4*D*_) was calculated once per pair from whole-gene A/G/P/T third-base frequencies under a single Frame-0 divergence filter, with uncertainty estimated via 2,000 genome-level cluster-bootstrap replicates (Methods). Across 13 independent low-to-moderate GC Arch 1 FPCQ loci (GC3 ≤ 0.45, 51 cross-genome pairs), excess 4D identity climbs sharply across the +1 ORF, peaking at +0.436 (observed 0.723 versus expected 0.287) directly over the CSLSDILE/KYFLS core (+75 to +99 aa relative to Motif IV). Excess identity stays elevated at +0.314 across +100 to +124 aa and drops abruptly to −0.014 immediately past the +1 stop codon (+125 to +149 aa; Fig. 2B). By contrast, 26 independent homology-negative control C5-MTases (182 pairs, selected with no stop-count filter) remain flat near zero (−0.045 to +0.056) across the entire alignment.

Second, to avoid pairwise pseudoreplication, we collapsed pairwise measurements to one mean inside (−30 to +120 aa) and one mean outside (the conserved C-terminal 75 aa containing Motifs IX–X) value per locus. All 13 Arch 1 FPCQ loci exhibited higher excess 4D identity inside the +1 span than in their own C-terminal collar, with a gene-level median excess of +0.258 inside versus +0.015 outside (observed 0.537 versus 0.298; Fig. 2C), giving a one-sided paired Wilcoxon *P* = 1.22×10^−4^. Strictly disjoint non-overlapping pair matchings with zero genome reuse confirmed the same localized enrichment across 200 randomizations (median one-sided exact paired Wilcoxon *P* = 0.0312), and disjoint FPCQ pairs remained strongly elevated over disjoint controls (one-sided Mann–Whitney *U P* = 2.50 × 10^−4^). This localized signal replicated independently in the phylogenetically distant Arch 1 TPCQ/SPCQ subfamily (7 independent loci, 12 pairs): six of seven loci scored higher inside than outside, with a gene-level median excess of +0.225 inside versus +0.035 outside (one-sided paired Wilcoxon *P* = 1.56 × 10^−2^; Fig. 2C). Because the 26 homology-negative controls themselves showed a modest baseline gradient (median +0.030 inside versus −0.037 outside), direct between-group gene-level tests provide the critical control for regional codon-usage effects. Both Arch 1 cohorts remained strongly enriched over controls in inside excess (one-sided Mann–Whitney *U* : FPCQ *P* = 2.58 × 10^−7^; TPCQ/SPCQ *P* = 8.19 × 10^−4^) and in the within-gene inside-minus-outside difference (FPCQ *P* = 6.45 × 10^−7^; TPCQ/SPCQ *P* = 3.28 × 10^−3^), with two-sided values reported in Supplementary Table S4a.

Third, we tested frame-specific stop-codon purging across all 30 unique canonical-PCQ (FPCQ, TPCQ, and SPCQ) intact Arch 1 genomes in GTDB R232 without any GC or stop-count filter (median all-codon whole-gene GC3 0.452; zero internal Frame-0 `TGA` codons). Counting stop codons across all five alternative reading frames (+1, +2, −0, −1, −2) within [−25.. + 110 aa] revealed strong purging restricted to Frame +1 (Fig. 2D; Supplementary Table S4c). Inside the exact same DNA sequences, Frame +1 dropped to a median of 0.0 stops (mean 0.70), significantly below every other alternative frame: medians were 8.0 in Frame +2, 2.0 in Frame −0, 3.0 in Frame −1, and 9.0 in Frame −2 (within-gene exact paired Wilcoxon, max one-sided *P* = 1.03×10^−4^). Benchmarking against a 1,000-replicate flanking-codon synonymous null—which preserves each gene’s exact Frame-0 amino-acid sequence, GC1/GC2, and non-overlapping codon usage—showed Frame +1 depletion in all 30 of 30 genomes, with observed median 0.0 versus 4.7 expected stops (exact paired Wilcoxon one-sided *P* = 9.31 × 10^−10^, two-sided *P* = 1.86 × 10^−9^). The same depletion held across all 14 genomes in the low-GC3 sensitivity subset (GC3 ≤ 0.45): 0.0 observed versus 6.8 expected stops (one-sided *P* = 6.10 × 10^−5^). By contrast, Frames +2, −1, and −2 showed zero stop depletion relative to the flanking null (Supplementary Table S4c). The sole secondary reduction occurred in Frame −0 (median 2.0 versus 3.8 expected, one-sided *P* = 2.30 × 10^−4^) and is explained mathematically by +1 stop-shadowing: reverse-complement stops encoded by Frame-0 `TTA`/`CTA` leucine codons—whose `TA` dinucleotide forms a Frame +1 `TAA`/`TAG` stop before any A/G-starting codon—were sharply depleted (mean 1.20 versus 3.24, one-sided *P* = 9.12 × 10^−6^), whereas the non-shadowing Frame −0 stop codon `TCA` (serine) was completely untouched (mean 1.20 versus 1.19, two-sided *P* = 0.973). This decomposition rules out frame-independent nucleic-acid structures or GC artifacts.

Fourth, at aligned columns within [−30.. + 120 aa] where the Frame-0 amino acid diverged between cross-genome pairs, the overlapping +1 amino acid remained identical far more often in Arch 1 FPCQ loci than in homology-negative controls. Collapsing to independent gene-level means yielded a median preservation rate of 18.4% across Arch 1 FPCQ loci (*n* = 13) versus 10.7% in controls (*n* = 26), a highly significant enrichment (one-sided Mann–Whitney *U P* = 2.40 × 10^−6^, two-sided *P* = 4.81 × 10^−6^). Restricting to maximum-cardinality disjoint non-overlapping pairs confirmed the same enrichment: 18.7% across six Arch 1 pairs versus 10.4% across ten control pairs (one-sided Mann–Whitney *U P* = 3.75 × 10^−3^). Across all 10 strictly low-GC (GC3 ≤ 0.38) Arch 1 FPCQ loci spanning bacteria and DPANN archaea, six positions spanning L-S-D-I-L-E and the lysine of KYFLS remained locked at 100% third-base identity despite extensive Frame-0 amino-acid turnover (coordinates in Supplementary Note S1). Together, these four orthogonal evolutionary tests establish that the +1 ORF inside intact Arch 1 C5-MTases is a genuine, purifyingly selected protein-coding gene.

### 2.4 Maximum-likelihood phylogenetics shows that intact dual-coding preceded split and fused architectures

Finding the CSLSDILE/KYFLS domain in three genomic configurations—Arch 1 intact dual-coding, Arch 2 split-Motif-IX, and Arch 3 C-terminal fusion—raises a central evolutionary question: which architecture arose first? Three competing models are possible (Fig. 3A): split-subunit M.EcoHK31I-like enzymes (Arch 2) could be ancestral, single-chain fusions (Arch 3) could be ancestral and later overprinted, or intact dual-coding (Arch 1) could have originated first and subsequently given rise to both Arch 2 and Arch 3.

**Figure 3.**
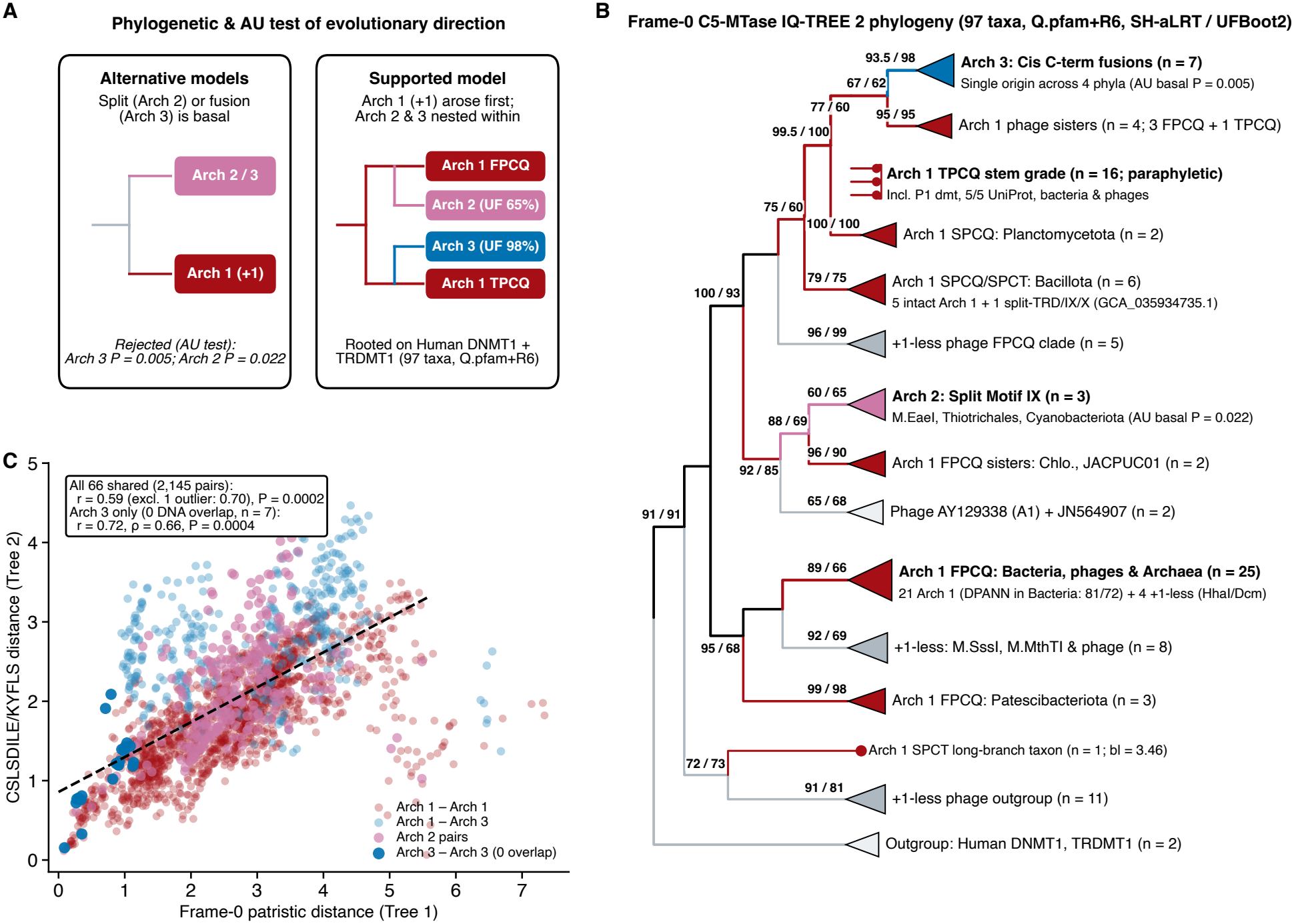
Outgroup-rooted maximum-likelihood phylogenetics and AU topology tests establish evolutionary direction from intact dual-coding (Arch 1) to derived split (Arch 2) and fused (Arch 3) lineages. **A**, Competing evolutionary models tested by dual phylogenies and 10,000-replicate AU topology tests (*Q*.pfam + R6), rejecting basal Arch 3 (*p*_AU_ = 0.0049) and basal Arch 2 (*p*_AU_ = 0.0224). **B**, Frame-0 C5-MTase catalytic-core ML phylogeny (Tree 1; 97 unique taxa, 185 MAFFT L-INS-i columns, IQ-TREE 2 under *Q*.pfam + R6, 1,000 SH-aLRT and 1,000 UFBoot2 replicates with `-bnni`) rooted on human DNMT1 and TRDMT1/DNMT2. Monophyletic subclades are collapsed to triangles and the 16-taxon Arch 1 TPCQ stem grade is shown as a paraphyletic comb (summing to 97 taxa), with +1-less clades labeled neutrally. Both Arch 2 (split Motif IX; nested inside Arch 1 FPCQ clades) and Arch 3 (C-terminal fusions; 93.5/98%, nested inside a 29-taxon TPCQ superclade at 99.5/100%) are younger derived clades, and archaeal DPANN loci nest within bacterial Arch 1 FPCQ. **C**, Pairwise patristic distance congruence between Tree 1 (Frame 0) and an independent harmonized ML tree of the CSLSDILE/KYFLS domain alone (Tree 2; 67 taxa, 77 columns, VT + G4) across all 66 shared taxa (2,145 pairs; Pearson *r* = 0.59, or 0.70 excluding one long-branch outlier; *ρ* = 0.64, Mantel *P* = 0.0002) and strictly within the zero-DNA-overlap Arch 3 subset (*n* = 7 taxa, 21 pairs; *r* = 0.72, *ρ* = 0.66, Mantel *P* = 0.0004).

To resolve this question, we assembled two harmonized, deduplicated datasets combining GTDB R232 loci, INPHARED phages (without duplicating Swiss-Prot phage P1 DAM_BPP1), UniProt Arch 2 and Arch 3 homologs, Swiss-Prot +1-less C5-MTase controls (including M.HhaI, *E. coli* Dcm, M.EcoRII, M.SssI, and archaeal M.MthTI), and eukaryotic outgroups (human DNMT1 and TRDMT1/DNMT2). Both alignments were built with MAFFT L-INS-i^40^ and analyzed in IQ-TREE 2^41^ under BIC-selected ModelFinder models^42^ with dual branch support (1,000 SH-aLRT and 1,000 `-bnni` UFBoot2 replicates; Methods). Tree 1 spans the Frame-0 catalytic core across 97 unique taxa and 185 trimmed columns under *Q*.pfam + R6, rooted on human DNMT1 and TRDMT1 (Fig. 3B). Tree 2 spans the CSLSDILE/KYFLS domain alone across 67 harmonized taxa and 77 columns under VT + G4, sharing all 7 Arch 3 and all 3 canonical Arch 2 representatives with Tree 1; uncollapsed phylogenies and full clade supports appear in Supplementary Fig. S1 and Supplementary Table S4.

Before interpreting clade states, we audited five UniProt TPCQ entries that initially appeared +1-less in protein records: Swiss-Prot phage P1 DAM_BPP1 plus four bacterial TrEMBL entries from *Xenorhabdus* and *Neisseria arctica* (Supplementary Table S3b). Retrieving their coding DNA from ENA and NCBI proved that all five carry intact, unannotated 133–163 aa +1 ORFs. With all reading frames verified at the nucleotide level, Tree 1, Tree 2, and 10,000-replicate approximately unbiased (AU) topology tests^43^ establish four evolutionary conclusions (Fig. 3B,C; Supplementary Table S4b).

First, Arch 3 in-frame C-terminal fusions evolved once from an already-overprinted Arch 1 TPCQ ancestor. All seven harmonized Arch 3 fusions spanning four bacterial phyla form a single strongly supported monophyletic clade in Tree 1 (SH-aLRT 93.5%, UFBoot2 98%) and cluster together in Tree 2 within a strongly supported 8-taxon clade (SH-aLRT 96.5%, UFBoot2 90%), joined only by a single non-shared long-branch *Paenibacillus* Arch 2 *β* subunit (Supplementary Fig. S1). Rather than sitting at the base of the tree, Arch 3 nests deeply inside a maximally supported 29-taxon TPCQ superclade (SH-aLRT 99.5%, UFBoot2 100%) in which every member carries the CSLSDILE/KYFLS system: 17 Arch 1 TPCQ enzymes (including phage P1 *dmt* and all DNA-verified UniProt TPCQ entries), 7 Arch 3 fusions, 3 phage FPCQ reverts, and 2 *Planctomycetota* SPCQ enzymes. Constraining Arch 3 to a basal position in Tree 1 severely degrades likelihood and is rejected by the AU test (Δ ln *L* = −53.21, *p*_AU_ = 0.0049; Supplementary Table S4b). De-overprinting into a single-chain C-terminal fusion therefore resolved an ancestral dual-coding state rather than preceding it.

Second, split-Motif-IX enzymes (Arch 2) also represent a derived lineage branching out of a separate Arch 1 FPCQ arm. In Tree 1, all three canonical Arch 2 taxa (M.EaeI, *Thiotrichales*, and *Cyanobacteriota*) cluster together with moderate support (SH-aLRT 59.9%, UFBoot2 65%; not resolved as monophyletic in the short 77-aa Tree 2 alignment) and nest firmly with Arch 1 FPCQ sisters: an inner 5-taxon clade with intact *Chloroflexota* and *JACPUC01* enzymes (SH-aLRT 88.3%, UFBoot2 69%) and an outer 7-taxon clade including phages AY129338 and JN564907 (SH-aLRT 92.2%, UFBoot2 85%). Constraining Arch 2 to be basal is rejected (Δ ln *L* = −41.11, *p*_AU_ = 0.0224), and constraining Arch 2 and Arch 3 to share a single origin is decisively rejected (Δ ln *L* = −171.19, *p*_AU_ = 5.19× 10^−89^; Supplementary Table S4b). Split-subunit and fused architectures thus arose independently from distinct Arch 1 subfamilies. Independently, the *Bacillota* split-TRD/IX/X lineage (GCA_035934735.1) nests cleanly inside the 6-taxon *Bacillota* Arch 1 SPCQ/SPCT clade (SH-aLRT 78.7%, UFBoot2 75%; Fig. 3B), showing that split-frame handoffs occurred in at least two distinct ways from intact Arch 1 ancestors.

These topology conclusions are robust to long-branch attraction and rooting choice. Re-inferring Tree 1 after removing its single extreme long-branch taxon (`A1_SPCT_Baci_10645`, terminal branch length 3.46; 96 taxa, *Q*.pfam + R6) left every clade placement unchanged or stronger, including Arch 3 monophyly (98.7% / 100%), the TPCQ+Arch 3 superclade (99.1% / 100%), and the Arch 2 inner 5-taxon clade (88.0% / 77%; Supplementary Table S4a). Midpoint rooting likewise recovered the exact same deeply nested placement of both Arch 2 and Arch 3.

Third, the Frame-0 methyltransferase and its +1 or C-terminal CSLSDILE/KYFLS domain co-evolved tightly across viral and cellular lineages (Fig. 3C). Across all 66 taxa shared between Tree 1 and Tree 2 (2,145 pairwise patristic distances), evolutionary distances correlate strongly (Pearson *r* = 0.592, Spearman *ρ* = 0.638, Mantel *P* = 0.0002), rising to *r* = 0.700 and *ρ* = 0.696 (*P* = 0.0002) after excluding the single long-branch outlier. Because Frame 0 and Frame +1 share DNA in Arch 1, we specifically tested non-overlapping pairs to rule out shared-nucleotide artifacts. Strictly within the seven Arch 3 C-terminal fusion taxa—where the catalytic core and C-terminal domain share zero nucleotide overlap—patristic congruence is even stronger (*r* = 0.722, *ρ* = 0.657, Mantel *P* = 0.0004), and cross-architecture Arch 1-versus-Arch 3 pairs (385 pairs) also correlate significantly (*r* = 0.320, *P* = 0.0010; *ρ* = 0.409, *P* = 0.0002; Supplementary Table S4a).

Fourth, the gene tree reflects horizontal gene transfer via phages and mobile elements alongside multiple gain or loss transitions, rather than a single vertical radiation. Archaeal DPANN copies (*Nanobdellota* and *Aenigmatarchaeota*) nest within bacterial Arch 1 FPCQ clades: *Nanobdellota* sits inside *Patescibacteriota* (SH-aLRT 80.7%, UFBoot2 72%), and both DPANN phyla fall inside a 25-taxon bacterial Arch 1 FPCQ clade (89.0% / 66%). Conventional +1-less enzymes such as M.HhaI, *E. coli* Dcm, M.EcoRII, M.MthTI, and M.SssI form discrete clusters interspersed across the tree (clade supports in Supplementary Table S4a), and constraining all CSLSDILE/KYFLS-bearing taxa to a single monophyletic clade is rejected (Δ ln *L* = −71.32, *p*_AU_ = 0.0132; Supplementary Table S4b). Because Fitch parsimony across the 95-taxon prokaryotic ingroup requires five binary transitions (six across the full 97-taxon tree, leaving the deepest root state ambiguous), we label +1-less clades neutrally. Taken together, our phylogenies and topology tests establish independent derived origins for Arch 2 and Arch 3 from Arch 1 and genuine co-evolution of the two domains without claiming that the earliest primordial C5-MTase was overprinted.

### 2.5 Structure prediction models recover a conserved Motif IX arginine-to-aromatic clamp across all three architectures

In the AlphaFold DB monomer model of the Arch 3 in-frame fusion A0A6N9NLZ4 (AF-A0A6N9NLZ4-F1, 485 aa)^36^, the C-terminal CSLSDILE/KYFLS core (residues 389–442) folds back onto the methyltransferase domain (residues 1–365), forming 85 inter-domain C*α*–C*α* contacts (*<* 8 Å) and 655 heavy-atom contacts (*<* 4.5 Å) with a minimum inter-domain PAE of 1.0 Å across Motif VIII, the TRD hinge, and Motif IX (full C-terminal extension metrics in Supplementary Table S5b). This interface centers on a tight 4.02 Å C*α*–C*α* contact between the conserved first arginine of Motif IX (R290) and the aromatic residue of KFYLS (Y411). This geometry raised a direct structural prediction: in full-length, Motif-IX-intact Arch 1 enzymes, does the separately translated +1 polypeptide dock in *trans* onto that same Motif VIII/TRD/Motif IX collar?

We tested this prediction using AlphaFold Server (AlphaFold 3)^44^ to co-fold six unlinked two-chain complexes across five independent diffusion models each, yielding 30 models in total (Fig. 4A,B; Table 1; per-model metrics in Supplementary Table S5a). The panel comprised four Motif-IX-intact Arch 1 pairs spanning all three evolutionary reservoirs— bacterial *A. soli*, archaeal DPANN *Nanobdellota*, and bacteriophage P1 *dmt* paired with either its 157-aa or 64-aa +1 product—alongside the experimentally verified heterodimer M.EaeI *α* + *β* (Arch 2 positive control) and +1-less M.HhaI paired with the *A. soli* +1 polypeptide as a negative control. M.HhaI provides a stringent fold-matched negative control because it carries a canonical Motif IX and aligns within 0.69 Å rigid-core RMSD of A0A6N9NLZ4.

**Table 1.** Predicted *trans* co-folding benchmark across all 30 AlphaFold 3 diffusion models (5-model mean *±* s.d. for every metric) compared with the *cis* Arch 3 reference (AF-A0A6N9NLZ4-F1) and rigid-core superimposed M.HhaI–DNA (PDB 1MHT; core RMSD 0.84 Å).

| **Complex (Arch / Role)** | **Chains (aa)** | **ipTM** | **pTM** | **Rank** | **Min PAE (Å)** | **R1–F/Y (Å)** | **COM vs. *cis* (Å)** | **Dock RMSD (Å)** | **DNA Cα (Å)** |
|---|---|---|---|---|---|---|---|---|---|
| M.EaeI *α* + *β* (A2, pos. ctrl) | 309 + 176 | 0.840 ± 0.000 | 0.814 ± 0.005 | 0.938 ± 0.010 | 0.92 ± 0.01 | 3.76 ± 0.01 (intra-*β*) | 2.45 ± 0.24 | 3.40 ± 0.20 | 7.53 ± 0.19 |
| Phage P1 *dmt* + 64aa (A1) | 473 + 64 | 0.830 ± 0.006 | 0.738 ± 0.007 | 0.910 ± 0.018 | 1.10 ± 0.01 | 3.78 ± 0.15 (*trans*) | 1.20 ± 0.28 | 2.06 ± 0.26 | 3.15 ± 0.55 |
| Phage P1 *dmt* + 157aa (A1) | 473 + 157 | 0.652 ± 0.007 | 0.734 ± 0.010 | 0.760 ± 0.011 | 1.16 ± 0.02 | 3.69 ± 0.04 (*trans*) | 1.00 ± 0.20 | 1.82 ± 0.18 | 3.56 ± 0.43 |
| Bacteria *A. soli* (A1) | 389 + 153 | 0.642 ± 0.007 | 0.686 ± 0.008 | 0.780 ± 0.011 | 1.13 ± 0.01 | 4.04 ± 0.01 (*trans*) | 2.40 ± 0.19 | 4.07 ± 0.14 | 8.42 ± 0.12 |
| Archaea *Nanobdellota* (A1) | 405 + 157 | 0.630 ± 0.011 | 0.630 ± 0.006 | 0.784 ± 0.017 | 1.06 ± 0.02 | 3.90 ± 0.06 (*trans*) | 6.69 ± 0.42 | 13.14 ± 0.69 | 6.10 ± 0.45 |
| AF-A0A6N9NLZ4-F1 (A3, *cis* ref) | 485 (1 ch) | — | — | — | 1.00 (inter-dom) | 4.02 (*cis*) | 0.00 | 0.00 | 4.12 |
| M.HhaI + *A. soli* +1 (neg. ctrl) | 327 + 153 | 0.160 ± 0.043 | 0.666 ± 0.005 | 0.418 ± 0.038 | 16.68 ± 2.67 | 24.93 ± 7.37 (none) | 17.48 ± 8.41 | 31.59 ± 6.78 | 5.72 ± 8.27 |

**Figure 4.**
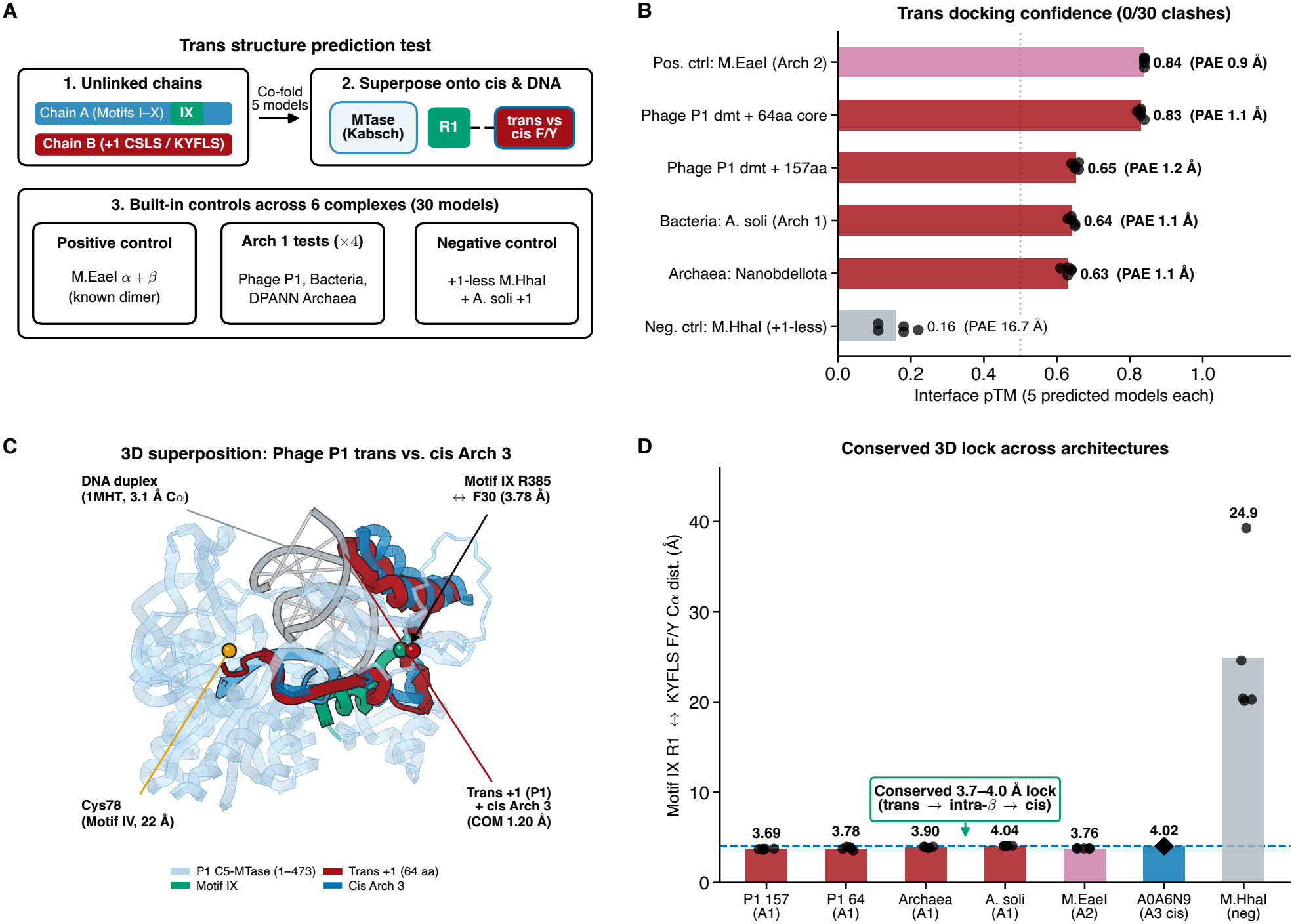
Structure prediction models reproduce the *cis* Motif VIII/IX clamp and reveal a conserved 3.7–4.0 Å Motif IX R1 to KYFLS F/Y lock across all three architectures. **A**, Two-chain *trans* co-folding design with positive (M.EaeI *α* + *β*) and negative (+1-less M.HhaI + *A. soli* +1) controls across 6 complexes (30 models). **B**, Interface pTM (bars = 5-model mean, black dots = individual models) and mean minimum inter-chain PAE across all 6 complexes (0/30 steric clashes). **C**, Rigid Rossmann-core 3D superposition (1MHT-to-A0A6N9NLZ4 core RMSD 0.84 Å) of the predicted Phage P1 *dmt* + 64-aa +1 *trans* complex (Frame-0 core in light blue, Motif IX in bluish green, +1 microprotein in deep red) onto the *cis* Arch 3 domain of AF-A0A6N9NLZ4-F1 (blue; 5-model COM distance 1.20 *±* 0.28 Å) and the M.HhaI–DNA crystal structure (PDB 1MHT; DNA duplex in gray flanking the TRD rim at 3.15 *±* 0.55 Å C*α*; catalytic Cys78 in orange, 22 Å away). **D**, Conserved C*α*–C*α* distance between Motif IX R1 and the homologous aromatic residue of KYFLS/RYFLS/ESFLN/KFYLS across all 5 models of every Arch 1 *trans* complex, intra-*β* Arch 2 (M.EaeI B:R152–F78), *cis* Arch 3 (A0A6N9NLZ4 R290–Y411), and the negative control M.HhaI (24.9 Å).

Across all 30 models (zero steric clashes), AlphaFold 3 cleanly separated true Arch 1 and Arch 2 complexes from the negative control (Fig. 4B; Table 1). Positive-control M.EaeI scored ipTM 0.840 ± 0.000 with minimum inter-chain PAE 0.92 ± 0.01 Å. All four full-length Motif-IX-intact Arch 1 pairs achieved high interface confidence, with ipTM ranging from 0.630 to 0.830, minimum inter-chain PAE of 1.06–1.16 Å, and 837–1,454 heavy-atom contacts (*<* 4.5 Å; 5-model means). Bacteriophage P1 *dmt* paired with its compact 64-aa +1 product reached ipTM 0.830 ± 0.006 (ranking score 0.910 ± 0.018), virtually matching M.EaeI. By contrast, +1-less M.HhaI rejected docking in all five models (ipTM 0.160 ± 0.043, minimum PAE 16.68 ± 2.67 Å), confirming that AlphaFold 3 does not indiscriminately dock CSLSDILE/KYFLS onto arbitrary Motif-IX-bearing C5-MTases, although we note in Discussion that M.HhaI’s +1-less clade also lacks paired-MSA co-evolutionary depth.

Superimposing Chain A of all 30 models onto *cis* AF-A0A6N9NLZ4-F1 using strictly rigid Rossmann-core anchors— explicitly excluding the mobile Motif IV base-flipping loop, which shifts ∼ 27 Å upon DNA binding (Chain A core RMSD 0.49–1.51 Å; Methods)—revealed tight geometric convergence across all five diffusion models per complex (Fig. 4C,D; Table 1). Without any covalent linker, the *trans*-docked CSLSDILE/KYFLS core in phage P1 and bacterial *A. soli* lands directly onto the *cis* binding pocket: center-of-mass distances to *cis* A0A6N9NLZ4 are 1.00 ± 0.20 Å for P1 157-aa, 1.20 ± 0.28 Å for P1 64-aa, and 2.40 ± 0.19 Å for *A. soli*, with unaligned backbone docking RMSDs of 1.82–4.07 Å matching or exceeding positive-control M.EaeI (Table 1; internal fold RMSDs in Supplementary Table S5b). In archaeal *Nanobdellota*, the C-terminal flanking helices swing outward (COM 6.69 ± 0.42 Å), yet the primary anchor contact stays locked in place.

In all 20 Arch 1 *trans* models, the homologous first arginine of Motif IX packs against the homologous aromatic residue of KYFLS/RYFLS at 3.69–4.04 Å C*α*–C*α*, matching the 4.02 Å *cis* contact in A0A6N9NLZ4 (Fig. 4D; residue-pair mappings in Supplementary Table S5b). In Arch 2 M.EaeI, where Motif IX sits at the C-terminus of *β*, the exact same residue pair (B:R152–B:F78) is preserved at 3.76 ± 0.01 Å across all five models as an intra-subunit contact. Superimposing the ternary M.HhaI–DNA–SAH crystal structure (PDB 1MHT; 0.84 Å rigid-core RMSD)^20^ places the CSLSDILE/KYFLS clamp far from both the catalytic nucleophile (22.3–28.0 Å C*α* across Arch 1 and *cis* Arch 3) and the SAH cofactor (18.9–19.5 Å C*α*). Instead, the clamp sits directly along the DNA-facing TRD/Motif IX rim, within 3.15–8.42 Å C*α* (1.20– 4.62 Å heavy-atom distance) of superimposed apo-docked 1MHT DNA (Fig. 4C; full distance audit in Supplementary Table S5b).

### 2.6 Bacteriophage P1 dmt encodes a compact +1 microprotein core ready for genetic validation in Escherichia coli

Finding an Arch 1 locus inside *dmt* of bacteriophage P1 (GenBank AF234172, 754 aa; Fig. 5A) places this gene family inside a genetically tractable model system of *E. coli* ^31–33^. In phage P1, Dmt is a two-domain fusion comprising an N-terminal C5-MTase domain (residues 1–473, with intact Motifs I–X including active-site Cys78 and Motif IX R385) linked to a C-terminal N6-adenine Dam methyltransferase domain (residues 485–754) required for *pac*-site methylation and phage DNA packaging^31–33^. Nested inside the C5-MTase domain lies an unannotated 163-codon stop-free +1 ORF (*dmt* nucleotides 299–790; genomic coordinates in Fig. 5A and Supplementary Note S1) carrying two internal in-frame ATG codons preceded by canonical GGAG Shine–Dalgarno motifs. The upstream site (7-nt spacer) predicts a 157-aa polypeptide, while the downstream site (8-nt spacer) predicts a compact 64-aa microprotein beginning immediately upstream of the CLLSQVLE/RYFLS core.

**Figure 5.**
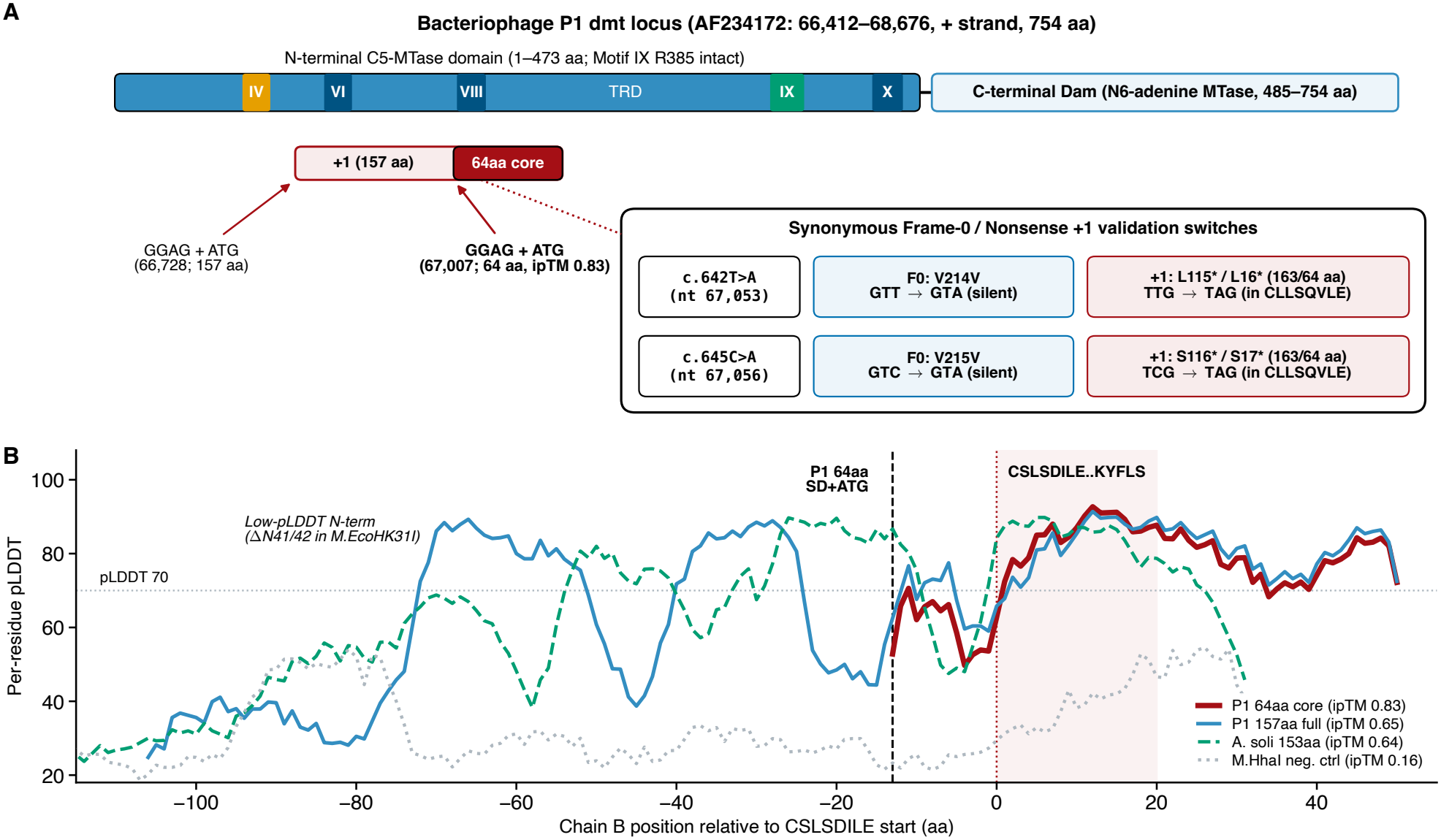
Bacteriophage P1 *dmt* harbors a compact +1 microprotein core and provides single-nucleotide synonymous validation switches. **A**, To-scale map of phage P1 *dmt* (AF234172: 66,412–68,676, 754 aa), highlighting the N-terminal C5-MTase domain (blue, Motifs IV–X intact), C-terminal Dam adenine methyltransferase domain (light blue), and embedded 163-aa stop-to-stop +1 ORF (nt 66,710–67,201) with its two internal GGAG Shine–Dalgarno + ATG start sites (157 aa and 64 aa core). Inset shows the two primary codon-neutral single-nucleotide mutations (*dmt* c.642T*>*A and c.645C*>*A) that are synonymous in Frame 0 (V214V, V215V) while introducing premature amber stop codons inside CLLSQVLE in Frame +1 (L115*/L16* and S116*/S17* in the 163-aa stop-to-stop and 64-aa core numbering, respectively; Table 2). **B**, Per-residue pLDDT profiles across Chain B aligned at the start of CSLSDILE (position 0), showing a low-pLDDT N-terminal region matching the ΔN41/42 functional boundary of M.EcoHK31I *β*^24,26^ and a sharp pLDDT rise at the 64-aa SD+ATG start (vertical dashed line) that raises ipTM from 0.65 to 0.83.

Per-residue pLDDT profiles across all full-length Arch 1 +1 chains explain why trimming the phage P1 +1 product from 157 aa to the 64-aa SD+ATG core raised ipTM from 0.652 to 0.830 (Fig. 5B). Across phage P1, *A. soli*, and *Nanobdellota*, the N-terminal half of the modeled ATG-to-stop +1 chains (153–157 aa; Table 1) shows low structural confidence (mean pLDDT 43.6–58.9), whereas pLDDT rises sharply across the C-terminal WMNW–CSLSDILE–KYFLS core (78.5–84.5). This boundary mirrors both the downstream peak of our 4D synonymous conservation scan (+75 to +120 aa; Fig. 2B) and the N-terminal deletion mapping of M.EcoHK31I *β* by Fung et al.^24^. In that study, deleting residues 1–41 (ΔN41) caused a 16-fold drop in activity while preserving residual function, deleting residue 42 (ΔN42) abolished detectable methylation activity, and extending truncation to residue 46 (ΔN46)—cutting directly into the conserved Motif VIII-contacting helix upstream of CTLSQVLE—increased *K*_*d*_ roughly 95-fold (to ∼ 5.3 *µ*M)^24,26^. Together, these observations raise the testable hypothesis that the active translated product in many Arch 1 loci is a compact 64–85 aa microprotein initiated from an internal Shine–Dalgarno site rather than the full stop-to-stop span.

**Table 2.**
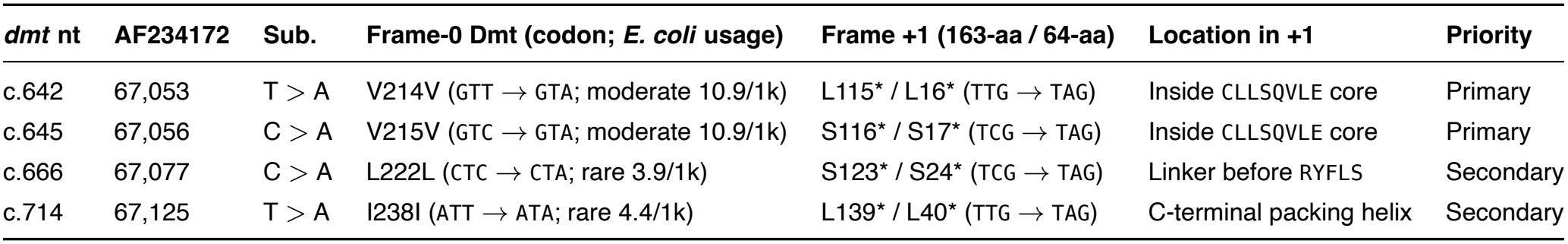
**Verified single-nucleotide validation mutations in bacteriophage P1 *dmt* (GenBank AF234172) that knock out the +1 reading frame via amber (**`TAG`**) stops without altering Frame-0 Dmt. Perform assays in a non-amber-suppressor (*sup***^0^**) *E. coli* host (e.g**., **MG1655, W3110, BL21)**.

To enable genetic perturbation without altering a single amino acid of Frame-0 P1 Dmt, we verified four single-nucleotide substitutions within CLLSQVLE/RYFLS directly against the AF234172 coding sequence that are strictly synonymous in Frame 0 while introducing premature amber (`TAG`) stops in Frame +1 (Table 2; Fig. 5A). We prioritize c.642T*>*A (V214V) and c.645C*>*A (V215V) as primary alleles because both terminate the +1 reading frame directly inside `CLLSQVLE` using moderate-frequency *E. coli* valine codons, whereas c.666C*>*A and c.714T*>*A introduce rarer Frame-0 codons and serve as secondary alleles (exact coordinates and codon usage in Table 2). Because all four alleles introduce `TAG` stops, genetic assays should use a non-amber-suppressor (*sup*^0^) *E. coli* host such as MG1655, W3110, or BL21, avoiding *supE44*/*glnV* suppressor strains such as C600, DH5*α*, or JM109.

## 3. Discussion

### 3.1 A unified structural mechanism for the evolution of split-subunit and fused C5-methyltransferases

The bizarre split-subunit architecture of the M.EcoHK31I and M.EaeI methyltransferases has stood evolutionarily curious for thirty years. Standard understanding of evolution cannot readily explain transfer of an essential motif to an overlapping *β* subunit without passing through a non-functional intermediate. Our structural and phylogenetic findings are able to resolve this paradox with a three-part evolutionary process. We propose that initially a full-length methyltransferase obtained the Arch 1 structure, namely the +1 overprinted CSLSDILE/KYFLS gene. This overprinted gene product functionally coincided with the already existing methyltransferase protein by docking to the Motif VIII, TRD, and Motif IX collar, additionally directly contacting Motif IX. Therefore, later, since this unannotated gene product already joined Motifs VIII and IX, no new interfaces were necessary or produced by the evolutionary resolutions of Arch 2 and Arch 3. Arch 2 on the FPCQ branch, including M.EcoHK31I and M.EaeI, could simply transfer Motif IX from *α* onto the C-terminus of the +1 *β* subunit, changing what was previously a *trans* contact into a *cis* contact in *β*. Arch 3 could evolve independently on a different branch, simply by moving the discovered CSLSDILE/KYFLS region to the C-terminus while changing its frame to match Frame 0. This in practice removed the dual-coding conflict while converting the contact originally in *trans* to an intra-chain *cis* contact. Even further, the two paralogs that have not only the CSLSDILE/KYFLS motif and Motif IX but also the TRD and Motif X in the +1 Frame (GCA_035934735.1), while terminating the canonical ORF after Motif VIII, provide a clear example of how the already existing +1 architecture allows for fluid domain reassignment.

Additionally, our proposed model explains experimentally verified phenomena in M.EcoHK31I from 2006. Fung et al.^24^ demonstrated that the *α* subunit, without the *β* subunit, tends to form non-productive aggregates with DNA. They also demonstrated that truncating the N-terminal region of *β* destroys the catalytic properties of the enzyme starting at residue 42 (ΔN42), and further truncation to residue 46 (ΔN46) results in loss of binding affinity (approximately 95-fold)^24,26^. We use Alphafold 3 as a co-folding model, and demonstrate direct alignment of Residues 42 to 80 of the *β* component to the clamping core contacting Motif VIII and Motif IX (the conserved portion in Arch 1/Arch 3 homologs). Reasoning from this mapping, the binding clamp interface seen in the M.EcoHK31I enzyme did not evolve to support the split of the subunits, but rather preceded it. The plausible chain of events is likely that the subunit interface evolved prior the split of the motif to the +1 frame, and was an enabling component that allowed the motif to transition to the other frame without undergoing an intermediate loss of function stage.

### 3.2 Systematic blind spots in prokaryotic and viral proteome databases

Our work highlights the current limitations of broadly used genome annotation tools. Prokaryotic gene callers like PGAP and Prodigal have inherent failure modes (such as failing to annotate real overprinted genes), and automated proteome cleanup in UniProtKB removes obsolete or redundant entries^12,13^. These shortcomings of the current suite of tools result in databases that miss true homologs spanning broadly across prokaryotic domains. Almost 90% of the audited UniProtKB matches among top MMseqs2 hits for the CSLSDILE/KYFLS motif have been removed, and there exist no entries in Pfam or InterPro either. In fact, without further analysis we would have treated four bacterial methyltransferase systems as negative controls, though they actually contained the unannotated gene. The reference annotation of phage P1 *dmt* ^31^ would have been treated the same, but the presence of the motif converts it to a testable system. Further metagenomic and phage cataloging is underway, and as additional genomes continue to be deposited into databases, it is imperative that additional tests integrating a frame-agnostic statistical approach^9,38,39^ be used in order to preserve real signal, lest we continue deletion of conserved microproteins^10,11^.

### 3.3 Scope, structural modeling limitations, and open mechanistic hypotheses

Though the computational evidence is clear in this case, experimental validation of the overprinted gene’s presence and functional testing are still needed. Our computational work from four orthogonal analyses supports a coherent evolutionary signature (independent replication across subfamilies, preservation of the +1 amino acid across mutated sites, whole-gene composition-corrected 4D A/G/P/T conservation, and the removal of stop codons within the proposed gene in the posited frame). Additionally, we establish that the dual-coding Arch 1 precedes the Arch 2 and Arch 3 derivatives through phylogenetic mapping and AU tests rejecting the derivative architectures as basal, while utilizing the C-terminal fusion Arch 3 for patristic distance congruence testing to confirm co-evolution.

Additionally, our predicted co-folding with AlphaFold 3 points to the Motif VIII–TRD–Motif IX clamp structure being conserved. In 20 Arch 1 models with the overprinted polypeptide, mean ipTM was 0.63 to 0.83, while the negative control that does not encode the overprinted gene (M.HhaI) had a mean score of 0.16 when folded with the +1 polypeptide. Despite this strong evidence, AF3 uses a system of paired multiple sequence alignments in its predictions, which could inform our predicted Arch 1 dimer structures from relevant signal learned from the Arch 2 and Arch 3 systems. Our negative control also (intentionally, as a specificity control) is part of a clade without the overprinted gene. This does mean, though, that there are zero paired alignments to inform its potential structural partnership with the overprinted polypeptide, if it were to exist. Therefore, though we can infer some semblance of biophysical compatibility between the methyltransferase and +1 polypeptide, as well as a conserved geometry of the subunit interfaces, true dimer assembly must be validated for Arch 1 with biochemical assays.

Though we offer evidence as to the genetic existence and structural compatibility of the overprinted CSLSDILE/KYFLS clamp, its physiological importance remains to be derived in an experimental setting. In full-length cases (Arch 1 and Arch 3), Motif IX does not need to shift into the +1 frame; the canonical methyltransferase is fully encoded in Frame 0. After superposing *Haemophilus haemolyticus* C5-cytosine DNA methyltransferase M.HhaI (1MHT) based on the rigid cores, we can see structurally that the clamp region is far from the cysteine in the active site (22–28 Å). However, we also see in this superposition that the clamp sits close to the edge of the DNA-facing TRD/Motif IX region (3.2–8.4 Å between C*α*s and DNA). Existing experimental evidence has established formation of non-productive aggregates when the *α* subunit is without *β*^24^, which leads us to consider three functional hypotheses as to the purpose of the microprotein. First is that the clamp acts as a regulator tuning methylation kinetics and engagement of the target DNA, which is relevant to the model bacteriophage P1 system (adenine methylation is Dam-mediated, gates cleavage/packaging of *pac*, and is relevant for transcription and replication processes^31–33^). Second, the clamp could act as a blocking structure, structurally protecting the C-terminal region from proteases and anti-methyltransferase systems. Third, the component may broadly serve as a folding chaperone during interaction with DNA that acts via stabilization of the TRD–Motif IX region. The phage P1 system is a widely used experimental workhorse, as previously mentioned (and tractable in *sup*^0^ *E. coli* ): expression, binding, and function can be interrogated in the lab through a combination of +1 frame epitope tagging, +1 frame nonsense knockouts (Frame-0 silent, Table 2), and co-IP of the structurally predicted interface.

## 4. Materials and Methods

### 4.1 Prokaryotic and bacteriophage genome datasets

High-quality bacterial and archaeal representative genomes (*n* = 2, 339, one representative per bacterial order or archaeal family, CheckM completeness ≥ 85% and contamination ≤ 5%) and taxonomic metadata were obtained from GTDB Release 232^29^. A subset of complete bacteriophage genomes (*n* = 5, 063; 96 MB gzipped non-RefSeq GenBank FASTA) was retrieved from INPHARED^30^. Reviewed reference protein sequences were drawn from UniProtKB/Swiss-Prot^13^ (576,073 entries), supplemented with TrEMBL and ENA/NCBI coding nucleotide sequences fetched via the UniProt REST API, ENA Browser API, and NCBI E-utilities for DNA-level verification of the five UniProt TPCQ entries (Supplementary Table S3b) and Arch 2/Arch 3 homologs.

### 4.2 Identification and classification of C5-MTases and +1 overprinted loci

Raw genomic contigs across all 2,339 GTDB genomes and the 5,063 INPHARED phage genomes were translated in all six reading frames and scanned for C5-MTase catalytic cores using DIAMOND v2.2.7^45^ together with canonical Motif IV ([GASCVITL][FTSAVILYCMW]PC[QSNT]), Motif VI (`EN[VLIM]`), Motif VIII, Motif IX, and Motif X signatures. Candidate +1 CSLSDILE/KYFLS ORFs and in-frame C-terminal fusions were detected via six-frame DIAMOND blastp searches (*E* ≤ 10^−5^) seeded with initial bacterial/archaeal +1 hits, M.EaeI *β* (O52510), *Paramagnetospirillum* M3AAZ1, *Streptococcus* phage P0093 A0A286QMS3, the A0A6N9NLZ4 C-terminus, and the A0A136WGJ0 N-terminus. Every candidate locus was then audited at the genomic contig level for Frame-0 Motif IX/X continuity, downstream split ORFs, and +1 stop boundaries.

Dereplicated phage prevalence was computed via greedy centroid clustering on Frame-0 catalytic-core sequences (−40 to +115 aa relative to Motif IV) at 95%, 90%, and 80% pairwise amino-acid identity thresholds. Genomic neighborhoods (±5 non-overlapping ORFs ≥ 90 aa within ±12 kb) were annotated via DIAMOND blastp against Swiss-Prot (*E* ≤ 10^−5^). Database coverage and erasure were audited via MMseqs2^34^ against UniRef100, UniProtKB entry obsolescence records across 33 non-UniParc UniProtKB accessions (all hits with ≥ 49% query coverage plus top *E <* 2.5 × 10^−10^ UniProtKB matches; Supplementary Table S3a)^13^, InterPro/Pfam^35^, and Foldseek^37^ against PDB100, CATH50, and AlphaFold DB.

### 4.3 Unified composition-corrected 4D synonymous conservation and non-circular stop-purge tests

To measure purifying selection in Frame +1 without GC bias, stop-codon circularity, or pairwise pseudoreplication, we constructed global Needleman–Wunsch pairwise protein alignments across three independent-genome cohorts: intact Arch 1 FPCQ (GC3 ≤ 0.45, 13 loci, 51 pairs), intact Arch 1 TPCQ/SPCQ (GC3 ≤ 0.60, 7 loci, 12 pairs), and homology-negative low-GC FPCQ C5-MTase controls from the same GTDB panel (GC3 ≤ 0.45, 26 genomes, 182 pairs). Controls were selected with no stop-count filter and verified at DIAMOND *E >* 10^−3^ against all CSLSDILE/KYFLS seeds. Only aligned columns with identical Frame-0 residues belonging to non-stop-risk fourfold degenerate amino acids (Ala, Gly, Pro, Thr) were scored.

For every pair passing the uniform Frame-0 divergence filter (35–80% AA identity inside [−30.. + 120 aa] and 30–80% outside in the conserved C-terminal 75 aa spanning Motifs IX–X), expected third-position identity (EXP_4*D*_) was computed once from whole-gene A/G/P/T third-base frequencies (∑_*b*∈{A,C,G,T}_ *f*_1,*b*_*f*_2,*b*_) and applied identically to both the paired inside-versus-outside test and the 25-aa sliding window anchored at Motif IV PCQ (position 0). Sliding-window standard errors were estimated from 2,000 genome-level cluster-bootstrap replicates. Primary paired significance collapsed pairwise values to one mean inside and one mean outside excess per locus before applying one-sided paired Wilcoxon signed-rank tests. We supplemented these tests with strictly disjoint non-overlapping pair matchings across 200 randomizations and gene-level Mann–Whitney *U* tests comparing Arch 1 cohorts directly against the 26 controls (Supplementary Table S4a). Direct +1 amino-acid preservation at columns where Frame-0 amino acids diverged was evaluated by gene-level Mann–Whitney *U* tests (*n* = 13 versus 26 loci) and verified on maximum-cardinality disjoint pairs (*n* = 6 versus 10 pairs).

For the five-frame stop-codon test (+1, +2, −0, −1, −2 over [−25.. + 110 aa]), we included all 30 unique canonical-PCQ (FPCQ, TPCQ, SPCQ) intact Arch 1 genomes—excluding only the three non-PCQ SPCT *Bacillota* loci—with no GC filter and no stop-count filter, alongside a low all-codon GC3 ≤ 0.45 sensitivity subset (*n* = 14). Stop counts were evaluated both within-gene (one-sided exact paired Wilcoxon comparing Frame +1 against each other frame inside the exact same sequences) and against a paired within-gene flanking-codon synonymous null. For the null, 1,000 replicates per gene resampled Frame-0 synonymous codons inside [−25.. + 110 aa] from each gene’s own non-overlapping flanking codons outside [−35.. + 125 aa], preserving the exact Frame-0 amino-acid sequence, GC1/GC2, and gene-specific all-codon GC3. Observed versus null stop counts were compared by exact paired Wilcoxon signed-rank tests, together with separate counts of +1-shadowing `TTA`/`CTA` versus non-shadowing `TCA` Frame −0 stop codons (Supplementary Table S4c).

### 4.4 Maximum-likelihood phylogenetics, topology tests, and non-overlapping Mantel controls

We constructed two harmonized, deduplicated protein alignments: Tree 1 spans the Frame-0 catalytic core across Motifs I–VIII (97 unique taxa across Arch 1–3, +1-less controls, archaeal M.MthTI, and eukaryotic outgroups human DNMT1 and TRDMT1; taxon breakdown in Supplementary Note S1), and Tree 2 spans the CSLSDILE/KYFLS domain across 67 taxa (66 taxa shared with Tree 1 plus *Paenibacillus* Arch 2 *β* A0A1I2CIH5). Sequences were aligned with MAFFT v7.526 L-INS-i^40^ (`--localpair --maxiterate 1000`) and trimmed to columns with ≥ 50% occupancy (185 columns for Tree 1; 77 columns for Tree 2).

Maximum-likelihood trees were inferred with IQ-TREE 2 v2.4.0^41^ using ModelFinder^42^ BIC substitution-model selection (*Q*.pfam + R6 for Tree 1, ln *L* = −22, 815.88; VT + G4 for Tree 2, ln *L* = −7, 228.84) with 1,000 SH-aLRT replicates and 1,000 UFBoot2 replicates using `-bnni` (`-m MFP -B 1000 --alrt 1000 -bnni --seed 42`). Tree 1 was rooted on human DNMT1 and TRDMT1, and robustness was checked via midpoint rooting and a 96-taxon re-inference (ln *L* = −22, 351.72) excluding the single extreme long-branch taxon `A1_SPCT_Baci_10645` (branch length 3.46). Four competing hypotheses (*H*_1_: Arch 3 basal; *H*_2_: Arch 2 basal; *H*_3_: Arch 2 and Arch 3 monophyletic; *H*_4_: all +1/CSLSDILE taxa monophyletic) were inferred via constrained ML searches (`-g`) under *Q*.pfam + R6 and evaluated jointly against the unconstrained ML topology under shared FreeRate parameters using 10,000 RELL replicates of the AU, KH, and SH tests^43^ (`-z … -zb 10000 -au -zw`; unconstrained joint ln *L* = −22, 819.94; Supplementary Table S4b). Patristic congruence between Tree 1 and Tree 2 was quantified via Pearson *r*, Spearman *ρ*, and 5,000-permutation Mantel tests across all 66 shared taxa (2,145 pairs), excluding the long-branch outlier (65 taxa), strictly within the zero-DNA-overlap Arch 3 subset (7 taxa, 21 pairs), and across non-overlapping Arch 1-versus-Arch 3 cross-pairs (385 pairs).

### 4.5 Structure prediction and rigid-core 3D superposition

Two-chain *trans* protein complexes (six complexes, five diffusion models each, seed 42; input JSON in the repository) were predicted with AlphaFold Server (AlphaFold 3)^44^ under the Google DeepMind AlphaFold 3 Non-Commercial Terms of Use. Monomer reference structures (AF-A0A6N9NLZ4-F1, AF-O52510-F1, AF-M3AAZ1-F1) were retrieved from AlphaFold DB^36^, and the ternary M.HhaI–DNA–SAH crystal structure (1MHT) was retrieved from RCSB PDB^20^.

All 30 models are bundled in the repository and were audited programmatically without cherry-picking for 5-model mean ± population s.d. of ipTM, pTM, ranking score, clash count, minimum inter-chain PAE, inter-chain C*α* (*<* 8 Å) and heavy-atom (*<* 4.5 Å) contacts, and per-residue Chain B pLDDT (Table 1; Supplementary Table S5a). For all 3D comparisons against *cis* AF-A0A6N9NLZ4-F1 and 1MHT DNA/SAH, Chain A catalytic cores were superimposed via Kabsch singular-value decomposition strictly over rigid Rossmann-core anchors spanning Motifs IV, VI, VIII, IX, and X while excluding the mobile base-flipping catalytic loop M4[+2.. + 8]. This rigid core aligns 1MHT to A0A6N9NLZ4 at 0.84 Å RMSD across 46 C*α* atoms (anchor residue windows in Supplementary Note S1). Unaligned *trans*-versus-*cis* center-of-mass distances and backbone docking RMSDs were computed in homologous register across both the [C/G]SLSDILE and KYFLS/KFYLS blocks to accommodate the 5- versus 6-aa inter-motif linker, alongside homologous Motif IX R1 to KYFLS F/Y C*α*–C*α* distances and closest distances to superimposed 1MHT DNA, SAH, and the Motif IV catalytic cysteine (Supplementary Table S5b).

### 4.6 Data availability and competing interests

Multi-panel figures (Graphical Abstract and Figures 1–5) were generated programmatically from processed repository datasets using Matplotlib and Fignimble. All self-contained analysis scripts, processed census and control tables, UniRef100 obsolescence tables, trimmed alignments, IQ-TREE 2 phylogenies, model reports, and AU topology test outputs, AlphaFold 3 input JSON and all 30 model mmCIF and confidence files, and figure source scripts are openly available under an MIT license at https://github.com/koppikarp/c5mtase-plus1-overprint. The author declares no competing interests.

### 4.7 Use of AI-assisted tools

Large language model tools (Gemini 4 Neon) were used at the author’s direction for exploratory screening, computational pipeline and figure-script generation, and initial manuscript drafting. The author independently verified all code, underlying datasets, statistical analyses, and scientific claims, and takes full responsibility for the content of the manuscript.

