## Supplemental Information for "A Pan-Prokaryotic and Viral +1 Overprinted Gene Family Inside Full-Length C5-Cytosine DNA Methyltransferases Explains the Origin of Split-Subunit Methyltransferases"


Pratik Koppikar[1,*] | [1]University of Cambridge, Cambridge, United Kingdom | psk34@cam.ac.uk


Repository and raw datasets: https://github.com/koppikarp/c5mtase-plus1-overprint

---

#### Contents



- **Supplementary Figure S1:** Full uncollapsed IQ-TREE 2 maximum-likelihood phylogenies of Frame-0 C5-MTases (Tree 1, $n = 97$ taxa, `Q.pfam+R6`) and the CSLSDILE/KYFLS domain (Tree 2, $n = 67$ taxa, `VT+G4`).
- **Supplementary Table S1:** Complete census of all 45 verified GTDB R232 loci across 13 prokaryotic phyla.
- **Supplementary Table S2:** Complete census of all 39 C5-MTase +1 loci in the 5,063-genome INPHARED bacteriophage subset, Motif IV denominators, and dereplicated prevalence.
- **Supplementary Table S3:** UniRef100/UniProtKB database erasure audit ($n = 33$; S3a) and DNA-level reading-frame audit of five UniProt TPCQ entries plus one Arch 2 $\beta$ reference ($n = 6$; S3b).
- **Supplementary Table S4:** Complete summary of 4D conservation, IQ-TREE 2 clade support, AU topology tests (S4b), and five-frame stop-codon purging (S4c).
- **Supplementary Table S5:** Per-model AlphaFold 3 benchmark across all 30 diffusion models (S5a) and structural superposition / active-site / DNA proximity audit (S5b).
- **Supplementary Note S1:** Extended technical audits, viral coordinates, locked third-base coordinates, phylogenetic taxon composition, and rigid-core superposition windows.

### Supplementary Figure S1

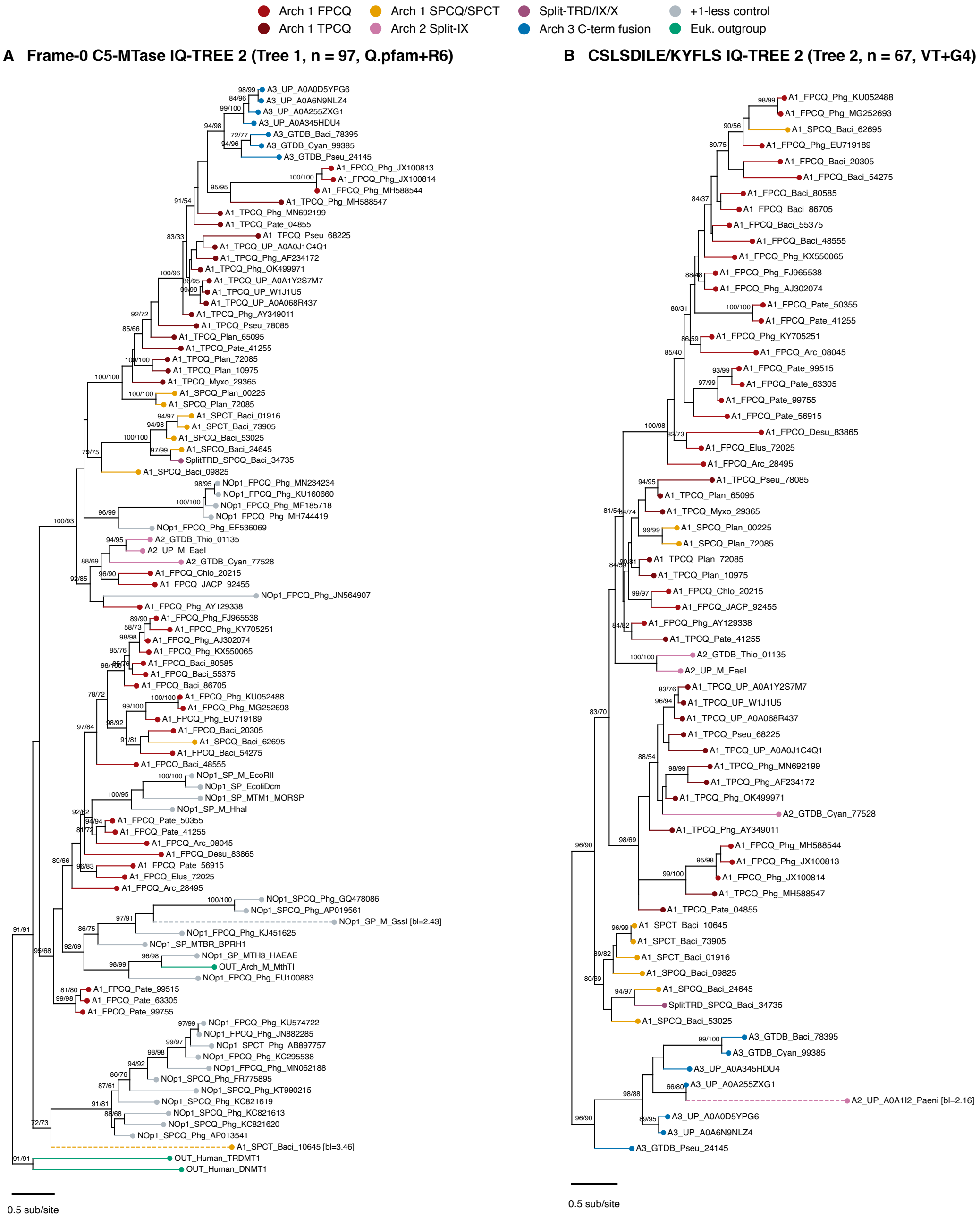


**Supplementary Figure S1. Full uncollapsed IQ-TREE 2 maximum-likelihood phylogenies supporting Figure 3.** **A**, Complete DNMT1/TRDMT1-rooted `Q.pfam+R6` ML phylogeny of the Frame-0 C5-MTase catalytic core (Tree 1; 97 unique non-redundant taxa, 185 MAFFT L-INS-i columns). The extreme long-branch taxon `A1_SPCT_Baci_10645` (branch length 3.46) is truncated visually with a dashed branch and annotated with its true length; removing this taxon in sensitivity re-inference (96 taxa, `Q.pfam+R6`) yields Arch 3 monophyly SH-aLRT 98.7% / UFBoot2 100% and TPCQ+Arch 3 superclade SH-aLRT 99.1% / UFBoot2 100%. **B**, Complete harmonized `VT+G4` ML phylogeny of the CSLSDILE/KYFLS domain (Tree 2; 67 taxa, 77 trimmed columns), rooted on the Arch 3 clade for display (note that the single non-shared long-branch taxon `A2_UP_A0A1I2_Paeni`, bl 2.16, clusters with Arch 3 via long-branch attraction in the 77-aa alignment; 8-taxon clade SH-aLRT 96.5% / UFBoot2 90%). Internal node labels report SH-aLRT / UFBoot2 (`-bnni`) support values where SH-aLRT $\geq 80$% or UFBoot2 $\geq 70$%.

### Supplementary Table S1: Complete Census of All 45 Verified GTDB R232 Loci

For the two *Bacillota* `GCA_035934735.1` Split TRD/IX/X paralogs, **+1 aa** reports the full continuous Frame +1 ORF length spanning CSLSDILE/KYFLS, TRD, Motif IX, and Motif X (476 and 477 aa) with the Frame-0 overlap length (120 aa) in parentheses.

| Genome | Domain | Phylum | Order | Motif IV | Architecture | F0 aa | +1 aa | GC% | Motif IX |
|---|---|---|---|---|---|---|---|---|---|
| GCA_964428495.1 | Archaea | Aenigmatarchaeota | GW2011-AR5 | FPCQ | Arch 1 (intact) | 372 | 192 | 35.5 | Frame 0 |
| GCA_000019165.1 | Bacteria | Bacillota | Heliobacteriales | SPCT | Arch 1 (intact) | Full | 135 | 58.0 | Frame 0 |
| GCA_000510645.1 | Bacteria | Bacillota | Thermicanales | SPCT | Arch 1 (intact) | Full | 135 | 49.1 | Frame 0 |
| GCA_000620305.1 | Bacteria | Bacillota | Desulfitibacterales | FPCQ | Arch 1 (intact) | 440 | 165 | 39.8 | Frame 0 (div.) |
| GCA_002224645.1 | Bacteria | Bacillota | Dehalobacteriales | SPCQ | Arch 1 (intact) | 752 | 144 | 44.2 | Frame 0 |
| GCA_002355375.1 | Bacteria | Bacillota | Aneurinibacillales | FPCQ | Arch 1 (intact) | 389 | 164 | 46.8 | Frame 0 |
| GCA_005473905.2 | Bacteria | Bacillota | Acetivibrionales | SPCT | Arch 1 (intact) | Full | 136 | 34.5 | Frame 0 |
| GCA_005848555.1 | Bacteria | Bacillota | Lachnospirales | FPCQ | Arch 1 (intact) | 447 | 204 | 45.0 | Frame 0 |
| GCA_031554275.1 | Bacteria | Bacillota | JARBTR01 | FPCQ | Arch 1 (intact) | 350 | 166 | 39.5 | Frame 0 |
| GCA_033880585.1 | Bacteria | Bacillota | Bacillales_A | FPCQ | Arch 1 (intact) | 413 | 163 | 39.2 | Frame 0 |
| GCA_048453025.1 | Bacteria | Bacillota | Thermincolales | SPCQ | Arch 1 (intact) | 636 | 134 | 43.1 | Frame 0 |
| GCA_900086705.1 | Bacteria | Bacillota | FLKF01 | FPCQ | Arch 1 (intact) | 365 | 161 | 38.6 | Frame 0 |
| GCA_902809825.1 | Bacteria | Bacillota | Sulfobacillales | SPCQ | Arch 1 (intact) | 548 | 279 | 70.9 | Frame 0 |
| GCA_963662695.2 | Bacteria | Bacillota | SK-Y3 | SPCQ | Arch 1 (intact) | 462 | 168 | 34.2 | Frame 0 (div.) |
| GCA_965220215.1 | Bacteria | Chloroflexota | SHYD01 | FPCQ | Arch 1 (intact) | 326 | 188 | 60.8 | Frame 0 |
| GCA_030583865.1 | Bacteria | Desulfobacterota | GWC2-55-46 | FPCQ | Arch 1 (intact) | 385 | 194 | 58.8 | Frame 0 |
| GCA_022072025.1 | Bacteria | Elusimicrobiota | F11 | FPCQ | Arch 1 (intact) | 440 | 219 | 49.0 | Frame 0 |
| GCA_016192455.1 | Bacteria | JACPUC01 | JACPUC01 | FPCQ | Arch 1 (intact) | 344 | 155 | 67.0 | Frame 0 (div.) |
| GCA_023229365.1 | Bacteria | Myxococcota_A | JAAYKL01 | TPCQ | Arch 1 (intact) | 440 | 185 | 64.9 | Frame 0 |
| GCA_017608045.1 | Archaea | Nanobdellota | JAFCGN01 | FPCQ | Arch 1 (intact) | 405 | 236 | 29.8 | Frame 0 |
| GCA_016699515.1 | Bacteria | Patescibacteriota | UM-FILTER-43-11 | FPCQ | Arch 1 (intact) | 472 | 143 | 46.4 | Frame 0 |
| GCA_016699755.1 | Bacteria | Patescibacteriota | CAIRYL01 | FPCQ | Arch 1 (intact) | 340 | 182 | 41.4 | Frame 0 |
| GCA_963663305.1 | Bacteria | Patescibacteriota | G963663305 | FPCQ | Arch 1 (intact) | 319 | 183 | 31.8 | Frame 0 |
| GCA_964356915.1 | Bacteria | Patescibacteriota | Ryanbacterales | FPCQ | Arch 1 (intact) | 404 | 259 | 45.2 | Frame 0 |
| GCA_964404855.1 | Bacteria | Patescibacteriota | CAYQLK01 | TPCQ | Arch 1 (intact) | 499 | 150 | 44.0 | Frame 0 |
| GCA_964641255.1 | Bacteria | Patescibacteriota | JAMCZE01 | FPCQ | Arch 1 (intact) | 423 | 241 | 48.0 | Frame 0 |
| GCA_964641255.1 | Bacteria | Patescibacteriota | JAMCZE01 | TPCQ | Arch 1 (intact) | 403 | 206 | 48.0 | Frame 0 |
| GCA_964650355.1 | Bacteria | Patescibacteriota | CAYXHB01 | FPCQ | Arch 1 (intact) | 365 | 206 | 44.9 | Frame 0 |
| GCA_008065095.1 | Bacteria | Planctomycetota | Gemmatales | TPCQ | Arch 1 (intact) | 489 | 201 | 68.0 | Frame 0 |
| GCA_022072085.1 | Bacteria | Planctomycetota | JAJVII01 | TPCQ | Arch 1 (intact) | 583 | 165 | 68.2 | Frame 0 |
| GCA_022072085.1 | Bacteria | Planctomycetota | JAJVII01 | SPCQ | Arch 1 (intact) | 694 | 178 | 68.2 | Frame 0 (div.) |
| GCA_964500225.1 | Bacteria | Planctomycetota | FEN-1346 | SPCQ | Arch 1 (intact) | 630 | 167 | 65.4 | Frame 0 |
| GCA_964610975.1 | Bacteria | Planctomycetota | WQYP01 | TPCQ | Arch 1 (intact) | 409 | 167 | 53.9 | Frame 0 |
| GCA_002168225.1 | Bacteria | Pseudomonadota | TMED2 | TPCQ | Arch 1 (intact) | 459 | 136 | 59.2 | Frame 0 (div.) |
| GCA_965178085.1 | Bacteria | Pseudomonadota | CBCXTS01 | TPCQ | Arch 1 (intact) | 409 | 159 | 39.3 | Frame 0 |
| GCA_041653515.1 | Archaea | Nanobdellota | WJKC01 | FPCQ | Arch 1 (interrupted) | – | 203 | 36.6 | Frame 0 |
| GCA_963663305.1 | Bacteria | Patescibacteriota | G963663305 | FPCQ | Arch 1 (interrupted) | – | 148 | 31.8 | Frame 0 |
| GCA_000775285.1 | Bacteria | Cyanobacteriota | Neosynechococcales | WPCQ | Arch 2 (split IX) | Full | 257 | 52.5 | Frame +1 |
| GCA_017901135.1 | Bacteria | Pseudomonadota | Thiotrichales | FPCQ | Arch 2 (split IX) | 314 | 186 | 53.5 | Frame +1 |
| GCA_963678395.1 | Bacteria | Bacillota | Acidaminococcales | TPCQ/fusion | Arch 3 (C-term fusion) | 457 | In-frame | 38.6 | Frame 0 |
| GCA_023151185.1 | Bacteria | Bacteroidota | JABWAT01 | TPCQ/fusion | Arch 3 (C-term fusion) | 452 | In-frame | 48.2 | Frame 0 |
| GCA_001899385.1 | Bacteria | Cyanobacteriota | Caenarcaniphilales | TPCQ/fusion | Arch 3 (C-term fusion) | 472 | In-frame | 26.4 | Frame 0 |
| GCA_012224145.1 | Bacteria | Pseudomonadota | Francisellales | TPCQ/fusion | Arch 3 (C-term fusion) | 409 | In-frame | 32.5 | Frame 0 |
| GCA_035934735.1 | Bacteria | Bacillota | Tissierellales | SPCQ | Split TRD/IX/X | 223 | 476 (120 ovl.) | 30.5 | Frame +1 (TRD–X) |
| GCA_035934735.1 | Bacteria | Bacillota | Tissierellales | SPCQ | Split TRD/IX/X | 224 | 477 (120 ovl.) | 30.5 | Frame +1 (TRD–X) |

### Supplementary Table S2: Complete Census of All 39 INPHARED Bacteriophage Subset +1 Loci

Motif IV denominator breakdown across all 230 C5-MTases in the 5,063-genome INPHARED phage subset: FPCQ 32/117 (27.4%), TPCQ 7/8 (87.5%), SPCQ 0/16, and 89 other Motif IV variants (0/89: 29 YPCQ, 15 IPCQ, 10 VPCS, 10 FPCT, 2 SPCT, and 23 minor variants). Frame-0 Motif IX/X status: 35/39 sit inside continuous Motif-IX-intact Frame-0 ORFs, of which 34/35 also retain canonical Frame-0 Motif X (including the three C5-MTase–Dam two-domain fusions AF234172, KU760857, and OK499971, carrying canonical `GNSMA` Motif X at the C-terminus of their N-terminal C5-MTase domain), while DQ466086 retains canonical Motif IX (`RRLTPKECFRLQ`) but terminates 24 aa short of Motif X relative to close homologs HG531805 and JX145341; 4/39 terminate Frame 0 early before Motif IX–X. Dereplicated phage prevalence (0 mixed clusters at all thresholds): $< 95\%$ identity: 18/121 clusters (14.9%); $< 90\%$ identity: 15/109 clusters (13.8%, TPCQ 5/6 [83.3%], FPCQ 10/47 [21.3%], SPCQ 0/10); $< 80\%$ identity: 11/92 clusters (12.0%, TPCQ 5/6 [83.3%]).

| GenBank Acc. | Motif IV | Architecture | Frame-0 aa | +1 ORF aa | Frame-0 IX | Frame-0 X | GC% | Seed ID% |
|---|---|---|---|---|---|---|---|---|
| AJ302074 | FPCQ | Arch 1 (intact) | 385 | 161 | Yes | Yes | 38.4 | 61.7 |
| DQ466086 | FPCQ | Arch 1 (intact) | 333 | 154 | Yes | No (C-trunc.) | 28.7 | 42.9 |
| FJ965538 | FPCQ | Arch 1 (intact) | 319 | 143 | Yes | Yes | 38.0 | 60.8 |
| HG531805 | FPCQ | Arch 1 (intact) | 357 | 154 | Yes | Yes | 28.4 | 42.9 |
| JX100809 | FPCQ | Arch 1 (intact) | 352 | 154 | Div/Split | Yes | 66.1 | 34.5 |
| JX100813 | FPCQ | Arch 1 (intact) | 352 | 154 | Div/Split | Yes | 66.2 | 34.5 |
| JX100814 | FPCQ | Arch 1 (intact) | 357 | 145 | Div/Split | Yes | 66.1 | 43.7 |
| JX145341 | FPCQ | Arch 1 (intact) | 357 | 154 | Yes | Yes | 29.6 | 42.9 |
| KU052488 | FPCQ | Arch 1 (intact) | 374 | 161 | Yes | Yes | 37.5 | 39.7 |
| KX228399 | FPCQ | Arch 1 (intact) | 357 | 154 | Yes | Yes | 29.0 | 42.9 |
| KX228400 | FPCQ | Arch 1 (intact) | 357 | 154 | Yes | Yes | 28.7 | 42.9 |
| KX550065 | FPCQ | Arch 1 (intact) | 377 | 160 | Yes | Yes | 38.3 | 54.4 |
| KX879643 | FPCQ | Arch 1 (intact) | 287 | 141 | Yes | Yes | 38.5 | 100.0 |
| KY065455 | FPCQ | Arch 1 (intact) | 377 | 160 | Yes | Yes | 38.4 | 54.4 |
| KY065487 | FPCQ | Arch 1 (intact) | 412 | 160 | Yes | Yes | 38.5 | 53.7 |
| KY065490 | FPCQ | Arch 1 (intact) | 363 | 160 | Yes | Yes | 38.1 | 52.3 |
| KY065493 | FPCQ | Arch 1 (intact) | 383 | 165 | Yes | Yes | 38.7 | 51.7 |
| KY705251 | FPCQ | Arch 1 (intact) | 287 | 141 | Yes | Yes | 39.2 | 100.0 |
| KY705252 | FPCQ | Arch 1 (intact) | 287 | 141 | Yes | Yes | 38.4 | 99.3 |
| KY705253 | FPCQ | Arch 1 (intact) | 287 | 141 | Yes | Yes | 38.6 | 100.0 |
| KY705255 | FPCQ | Arch 1 (intact) | 287 | 141 | Yes | Yes | 38.1 | 99.3 |
| LK985322 | FPCQ | Arch 1 (intact) | 357 | 154 | Yes | Yes | 28.2 | 42.9 |
| LN681539 | FPCQ | Arch 1 (intact) | 357 | 154 | Yes | Yes | 29.4 | 42.9 |
| LN681542 | FPCQ | Arch 1 (intact) | 357 | 154 | Yes | Yes | 28.9 | 42.9 |
| MG252693 | FPCQ | Arch 1 (intact) | 394 | 161 | Yes | Yes | 37.2 | 41.5 |
| MH588544 | FPCQ | Arch 1 (intact) | 357 | 152 | Div/Split | Yes | 65.7 | 39.1 |
| MH937506 | FPCQ | Arch 1 (intact) | 287 | 141 | Yes | Yes | 38.0 | 100.0 |
| MK202161 | FPCQ | Arch 1 (intact) | 287 | 141 | Yes | Yes | 38.1 | 100.0 |
| AY129338 | FPCQ | Arch 1 (interrupted) | 247 | 159 | Div/Split | No | 61.4 | 37.3 |
| AY855346 | FPCQ | Arch 1 (interrupted) | 260 | 154 | Div/Split | No | 28.8 | 42.9 |
| EU719189 | FPCQ | Arch 1 (interrupted) | 276 | 154 | Div/Split | No | 29.3 | 42.9 |
| KY065492 | FPCQ | Arch 1 (interrupted) | 260 | 160 | Div/Split | No | 38.4 | 54.4 |
| AF234172 | TPCQ | Arch 1 (intact) | 754 | 163 | Yes | Yes | 47.3 | 44.9 |
| AY349011 | TPCQ | Arch 1 (intact) | 370 | 156 | Div/Split | Yes | 65.3 | 62.1 |
| KU760857 | TPCQ | Arch 1 (intact) | 807 | 166 | Yes | Yes | 48.6 | 43.1 |
| MH588546 | TPCQ | Arch 1 (intact) | 328 | 149 | Div/Split | Yes | 63.7 | 44.6 |
| MH588547 | TPCQ | Arch 1 (intact) | 328 | 149 | Div/Split | Yes | 64.2 | 45.5 |
| MN692199 | TPCQ | Arch 1 (intact) | 507 | 172 | Div/Split | Yes | 54.5 | 54.9 |
| OK499971 | TPCQ | Arch 1 (intact) | 637 | 145 | Yes | Yes | 52.7 | 58.1 |

### Supplementary Table S3: Database Erasure Audit and DNA-Level Verification

**Table S3a.** All 33 audited non-UniParc UniProtKB matches among top MMseqs2 UniRef100 hits (query: *Aneurinibacillales* +1 polypeptide, GCA_002355375.1; selection criteria: all UniProtKB hits with $\geq 49\%$ query coverage plus top $E < 2.5 \times 10^{-10}$ matches): 29/33 (87.9%) marked deleted/obsolete; 4/33 active, all with 0 Pfam and 0 InterPro hits.

| Rank | Accession | UniProtKB Status | ID% | Q.Cov. | E-value | Organism (if active) | Pfam / InterPro |
|---:|---|---|---:|---:|---:|---|---|
| 1 | Q0R5A0 | deleted | 55.7% | 90.2% | 1.0e-40 | – | 0 / 0 |
| 2 | A0A0E0UZB9 | deleted | 47.9% | 95.4% | 2.7e-37 | – | 0 / 0 |
| 3 | A0A428C2B5 | deleted | 48.2% | 90.8% | 9.4e-37 | – | 0 / 0 |
| 4 | A0A3R9KVA1 | deleted | 50.0% | 75.8% | 7.7e-35 | – | 0 / 0 |
| 5 | A0A060QS82 | deleted | 41.7% | 89.5% | 2.5e-33 | – | 0 / 0 |
| 6 | A0A645HYN9 | deleted | 42.8% | 87.6% | 3.1e-32 | – | 0 / 0 |
| 7 | A0A081SA93 | deleted | 40.2% | 89.5% | 3.1e-32 | – | 0 / 0 |
| 8 | A0A0F9G3Z2 | deleted | 38.8% | 86.3% | 7.2e-31 | – | 0 / 0 |
| 9 | A0A4D6AF67 | deleted | 33.5% | 81.0% | 9.0e-30 | – | 0 / 0 |
| 10 | A0A0G1MCW7 | deleted | 39.8% | 85.0% | 9.0e-30 | – | 0 / 0 |
| 11 | D7GWH7 | deleted | 37.1% | 83.7% | 1.7e-29 | – | 0 / 0 |
| 12 | A0A0F9J4V1 | deleted | 39.3% | 100.0% | 8.2e-29 | – | 0 / 0 |
| 13 | A0A173VQH5 | deleted | 38.8% | 98.0% | 1.1e-28 | – | 0 / 0 |
| 14 | A0A286QMS3 | active | 49.5% | 77.8% | 1.4e-27 | Streptococcus phage P0093 | 0 / 0 |
| 15 | G6FBV4 | deleted | 49.5% | 79.7% | 1.9e-27 | – | 0 / 0 |
| 16 | A0A069AZW9 | deleted | 37.6% | 82.4% | 9.2e-27 | – | 0 / 0 |
| 17 | A0A174U5Z5 | deleted | 44.4% | 70.6% | 3.2e-26 | – | 0 / 0 |
| 18 | A0A3P5XT20 | active | 50.0% | 60.1% | 8.3e-26 | Streptococcus canis | 0 / 0 |
| 19 | A0A2M8Z2X8 | deleted | 31.1% | 86.3% | 1.6e-25 | – | 0 / 0 |
| 20 | A0A0C1M8B8 | deleted | 38.5% | 85.0% | 5.0e-24 | – | 0 / 0 |
| 21 | A0A0F9ILU5 | deleted | 35.6% | 83.0% | 4.5e-23 | – | 0 / 0 |
| 22 | A0A4D6B452 | deleted | 33.6% | 67.3% | 8.5e-23 | – | 0 / 0 |
| 23 | O52510 | active | 31.8% | 59.5% | 5.1e-21 | Klebsiella aerogenes | 0 / 0 |
| 26 | A0A943HXC9 | deleted | 30.3% | 51.6% | 7.6e-13 | – | 0 / 0 |
| 27 | A0A382WDW1 | deleted | 49.2% | 45.1% | 2.7e-12 | – | 0 / 0 |
| 28 | R7BID8 | deleted | 36.8% | 36.6% | 2.7e-12 | – | 0 / 0 |
| 29 | A0A374UQL1 | deleted | 27.5% | 41.2% | 3.2e-11 | – | 0 / 0 |
| 30 | A0A2J4JSK0 | deleted | 36.0% | 32.7% | 6.1e-11 | – | 0 / 0 |
| 31 | K1UL71 | deleted | 52.0% | 31.4% | 1.1e-10 | – | 0 / 0 |
| 33 | A7AY33 | deleted | 55.7% | 34.0% | 2.1e-10 | – | 0 / 0 |
| 53 | M3AAZ1 | active | 29.7% | 53.6% | 2.7e-07 | Paramagnetospirillum caucaseum | 0 / 0 |
| 56 | A0A7U9MVK5 | deleted | 22.5% | 50.3% | 9.5e-07 | – | 0 / 0 |
| 58 | A0A8D9NQQ0 | deleted | 28.1% | 49.0% | 2.4e-06 | – | 0 / 0 |

**Table S3b.** DNA-level reading-frame audit of five UniProt TPCQ entries initially appearing +1-less in protein records (5/5 carry intact unannotated +1 CSLSDILE/KYFLS ORFs with 0 internal stops) plus the Arch 2 $\beta$ reference `A0A1I2CIH5`.

| UniProt | Entry | Organism | ENA/GenBank | F0 aa | Motif IV | Intact +1? | +1 Stops |
|---|---|---|---|---:|---|---|---|
| W1J1U5 | W1J1U5_9GAMM | Xenorhabdus szentirmaii DSM 16338 | CDL83851.1 | 415 | TPCQ | Yes | 0 |
| A0A068R437 | A0A068R437_9GAMM | Xenorhabdus poinarii G6 | CDG21671.1 | 347 | TPCQ | Yes | 0 |
| A0A1Y2S7M7 | A0A1Y2S7M7_9GAMM | Xenorhabdus vietnamensis | OTA14635.1 | 413 | TPCQ | Yes | 0 |
| A0A0J1C4Q1 | A0A0J1C4Q1_9NEIS | Neisseria arctica | KLT73288.1 | 401 | TPCQ | Yes | 0 |
| Q71TL0 | DAM_BPP1 | Escherichia virus P1 (AF234172) | AF234172 | 754 | TPCQ | Yes | 0 |
| A0A1I2CIH5 | A0A1I2CIH5_9BACL | Paenibacillus algorifonticola (Arch 2 +1 beta subunit itself) | SFE68179.1 | 220 | N/A_beta_subunit | No (beta) | 8 |

### Supplementary Table S4: Evolutionary Selection, Phylogenetic Support, and AU Topology Tests

**Table S4a.** Summary of 4D synonymous conservation, 5-frame stop purging, IQ-TREE 2 clade support (1,000 SH-aLRT / 1,000 UFBoot2 with `-bnni`), Mantel congruence, and drop-long-branch sensitivity checks.

| Analysis / Cohort | Statistical Test / Model | Observed Effect | $P$-value / Check |
|---|---|---|---|
| 4D non-stop-risk excess (Arch 1 FPCQ, $n = 13$ loci / 51 pairs) | Inside vs. outside (paired 1-sided Wilcoxon) | Med. $+0.258$ vs. $+0.015$ (13/13) | $1.22 \times 10^{-4}$ |
| 4D non-stop-risk excess (Arch 1 TPCQ/SPCQ, $n = 7$ loci / 12 pairs) | Inside vs. outside (paired 1-sided Wilcoxon) | Med. $+0.225$ vs. $+0.035$ (6/7) | 0.0156 |
| 4D inside excess: FPCQ vs. +1-less controls ($n = 13$ vs. 26) | Between-group MWU (1-sided / 2-sided) | Med. $+0.258$ vs. $+0.030$ | $2.58 \times 10^{-7}$ / $5.16 \times 10^{-7}$ |
| 4D inside$-$outside $\Delta$: FPCQ vs. controls ($n = 13$ vs. 26) | Between-group 1-sided Mann–Whitney $U$ | Delta enrichment | $6.45 \times 10^{-7}$ |
| 4D inside excess: TPCQ/SPCQ vs. controls ($n = 7$ vs. 26) | Between-group MWU (1-sided / 2-sided) | Med. $+0.225$ vs. $+0.030$ | $8.19 \times 10^{-4}$ / 0.0016 |
| 4D inside$-$outside $\Delta$: TPCQ/SPCQ vs. controls ($n = 7$ vs. 26) | Between-group 1-sided Mann–Whitney $U$ | Delta enrichment | 0.0033 |
| 4D disjoint non-overlapping pairs (200 random matchings) | Zero genome reuse (paired 1-sided Wilcoxon) | Med. frac in$>$out 83.3% | 0.0312 |
| 4D greedy disjoint FPCQ vs. disjoint controls (6 vs. 10 pairs) | Zero genome reuse (1-sided MWU) | Med. $+0.195$ inside | $2.50 \times 10^{-4}$ |
| 5-frame stop purge: Frame +1 vs. flanking null ($n = 30$ genomes) | Exact paired Wilcoxon (1-sided / 2-sided) | Obs. med. 0.0 vs. null 4.7 (30/30) | $9.31 \times 10^{-10}$ / $1.86 \times 10^{-9}$ |
| 5-frame stop purge: low all-codon GC3 $\leq 0.45$ ($n = 14$) | Exact 1-sided paired Wilcoxon vs. flanking null | Obs. med. 0.0 vs. null 6.8 (14/14) | $6.10 \times 10^{-5}$ |
| 5-frame stop purge: Frame +1 vs. all 4 other frames ($n = 30$) | Within-gene max paired Wilcoxon (1s / 2s) | Max $P$ across $+2, -0, -1, -2$ | $1.03 \times 10^{-4}$ / $2.05 \times 10^{-4}$ |
| Frame $-0$ shadowing: `TTA`/`CTA` vs. `TCA` ($n = 30$) | Exact paired Wilcoxon vs. flanking null | TTA/CTA 1.20 vs. 3.24; TCA 1.20 vs. 1.19 | $9.12 \times 10^{-6}$ / 0.9732 |
| +1 AA preservation at Frame-0-divergent sites ($n = 13$ vs. 26) | Gene-level MWU (1s / 2s; disjoint 6 vs. 10) | 18.4% vs. 10.7% (18.7% vs. 10.4%) | $2.40 \times 10^{-6}$ / $4.81 \times 10^{-6}$ (0.0037) |
| Phylogeny Tree 1: Arch 3 monophyly ($n = 7$ taxa, 4 phyla) | IQ-TREE 2 Q.pfam+R6 (SH-aLRT / UFBoot2) | SH 93.5%, UFBoot 98% | Drop-LB: 98.7% / 100% |
| Phylogeny Tree 1: TPCQ + Arch 3 superclade ($n = 29$ taxa) | IQ-TREE 2 Q.pfam+R6 (SH-aLRT / UFBoot2) | SH 99.5%, UFBoot 100% | Drop-LB: 99.1% / 100% |
| Phylogeny Tree 1: Arch 2 monophyly / inner 5 / outer 7 | IQ-TREE 2 Q.pfam+R6 (SH-aLRT / UFBoot2) | 59.9/65%, 88.3/69%, 92.2/85% | Drop-LB: 63.8/67%, 88.0/77% |
| Phylogeny Tree 1: Bacillota Split-TRD/IX/X in SPCQ ($n = 6$) | IQ-TREE 2 Q.pfam+R6 (SH-aLRT / UFBoot2) | SH 78.7%, UFBoot 75% | Drop-LB: 77.2% / 76% |
| Phylogeny Tree 1: DPANN in Patescibacteriota / Bact. FPCQ | IQ-TREE 2 Q.pfam+R6 (SH-aLRT / UFBoot2) | 80.7/72% ($n = 3$); 89.0/66% ($n = 25$) | HGT into Archaea |
| Phylogeny Tree 1: +1-less control clusters | IQ-TREE 2 Q.pfam+R6 (SH-aLRT / UFBoot2) | HhaI/Dcm/EcoRII/MTM1: 99.7/95% | MthTI/HaeIII: 96/98%, SssI: 71/63% |
| Patristic congruence Tree 1 vs. Tree 2 (all 66 shared taxa) | Pearson $r$ / Spearman $\rho$ (5,000 Mantel perms) | $r = 0.592, \rho = 0.638$ | $2.00 \times 10^{-4}$ |
| Patristic congruence excl. long-branch outlier (65 taxa) | Pearson $r$ / Spearman $\rho$ (5,000 Mantel perms) | $r = 0.700, \rho = 0.696$ | $2.00 \times 10^{-4}$ |
| Patristic congruence Arch 3 only (zero DNA overlap, $n = 7$) | Pearson $r$ / Spearman $\rho$ (5,000 Mantel perms) | $r = 0.722, \rho = 0.657$ | $4.00 \times 10^{-4}$ |
| Patristic congruence Arch 1 vs. Arch 3 cross-pairs ($n = 385$) | Pearson $r$ / Spearman $\rho$ (5,000 Mantel perms) | $r = 0.320, \rho = 0.409$ | 0.0010 |

**Table S4b.** Approximately Unbiased (AU) topology tests on Tree 1 (97 taxa, `Q.pfam+R6`, 10,000 RELL resamplings in IQ-TREE 2 `-z`) comparing the unconstrained ML tree against constrained alternative evolutionary hypotheses. Note that IQ-TREE 2 `-z` evaluates all candidate topologies jointly under a single shared set of `Q.pfam+R6` FreeRate parameters (yielding unconstrained $\ln L = -22,819.94$ versus $-22,815.88$ when FreeRate parameters are freely optimized on the unconstrained Tree 1 alone).

| Topology Hypothesis | $\ln L$ | $\Delta \ln L$ | bp-RELL | $p$-KH | $p$-SH | c-ELW | $p$-AU | Result |
|---|---:|---:|---:|---:|---:|---:|---:|---:|
| Unconstrained ML (Arch 1 ancestral; Arch 2 & 3 derived) | -22819.94 | 0.00 | 0.9750 | 0.9850 | 1.0000 | 0.9750 | 0.9930 | **Supported** |
| Arch 3 C-terminal fusions basal | -22873.14 | 53.21 | 0.0024 | 0.0042 | 0.0471 | 0.0025 | 0.0049 | **Rejected** |
| Arch 2 split-Motif-IX basal | -22861.05 | 41.11 | 0.0142 | 0.0154 | 0.1420 | 0.0145 | 0.0224 | **Rejected** |
| Arch 2 + Arch 3 monophyletic | -22991.13 | 171.19 | 0.0000 | 0.0000 | 0.0000 | $7.43 \times 10^{-31}$ | $5.19 \times 10^{-89}$ | **Rejected** |
| All +1/CSLSDILE taxa monophyletic | -22891.26 | 71.32 | 0.0082 | 0.0107 | 0.0277 | 0.0083 | 0.0132 | **Rejected** |

**Table S4c.** Complete five-frame stop-codon audit across all 30 unique canonical-PCQ intact Arch 1 genomes in GTDB R232 ($[-25..+110$ aa$]$, no GC or stop-count filter; median all-codon whole-gene GC3 = 0.452; zero internal Frame-0 `TGA` codons). Null expectation uses 1,000 within-gene flanking-codon synonymous replicates outside $[-35..+125$ aa$]$. Frame $-0$ decomposition: $+1$-shadowing `TTA`/`CTA` mean 1.20 vs. 3.24 expected (1-sided $P = 9.12 \times 10^{-6}$); non-shadowing `TCA` mean 1.20 vs. 1.19 expected (2-sided $P = 0.973$).

| Reading Frame | Obs. Med. (Mean) | Null Med. (Mean) | Depleted | vs. Null $P$ (1s / 2s) | Within-Gene +1 $<$ Frame (1s / 2s) |
|---|---|---|---|---|---|
| Frame $+1$ | 0.0 (0.70) | 4.7 (5.46) | 30/30 | $9.31 \times 10^{-10}$ / $1.86 \times 10^{-9}$ | Reference |
| Frame $+2$ | 8.0 (8.10) | 8.2 (8.38) | 16/30 | 0.3425 / 0.6850 | $1.30 \times 10^{-8}$ / $2.61 \times 10^{-8}$ |
| Frame $-0$ | 2.0 (2.40) | 3.8 (4.43) | 22/30 | $2.30 \times 10^{-4}$ / $4.60 \times 10^{-4}$ | $1.03 \times 10^{-4}$ / $2.05 \times 10^{-4}$ |
| Frame $-1$ | 3.0 (2.87) | 2.9 (2.97) | 18/30 | 0.2386 / 0.4771 | $7.54 \times 10^{-6}$ / $1.51 \times 10^{-5}$ |
| Frame $-2$ | 9.0 (7.87) | 6.5 (5.78) | 6/30 | 1.0000 / $9.90 \times 10^{-5}$ | $5.22 \times 10^{-8}$ / $1.04 \times 10^{-7}$ |

### Supplementary Table S5: AlphaFold 3 Benchmark and Structural Superposition Audit

**Table S5a.** Per-model metrics across all six two-chain complexes (five diffusion models each, seed 42; 0/30 steric clashes) evaluated programmatically against *cis* `AF-A0A6N9NLZ4-F1` (Motif IX R290–Y411 = 4.02 Å) and rigid-core superposed M.HhaI–DNA (PDB 1MHT; 0.84 Å core RMSD).

| Complex | Mod. | ipTM | pTM | Rank | MinPAE | R1–F/Y | COM | DockRMSD | Contacts | Clash |
|---|---|---|---|---|---|---|---|---|---|---|
| Phage P1 dmt + 64aa (A1) | 0 | 0.83 | 0.75 | 0.94 | 1.11 | 3.91 | 1.44 | 2.47 | 1025 | 0 |
| Phage P1 dmt + 64aa (A1) | 1 | 0.83 | 0.74 | 0.92 | 1.11 | 3.77 | 1.19 | 1.91 | 914 | 0 |
| Phage P1 dmt + 64aa (A1) | 2 | 0.82 | 0.73 | 0.90 | 1.10 | 3.96 | 0.68 | 1.76 | 1246 | 0 |
| Phage P1 dmt + 64aa (A1) | 3 | 0.84 | 0.73 | 0.90 | 1.09 | 3.72 | 1.21 | 1.92 | 889 | 0 |
| Phage P1 dmt + 64aa (A1) | 4 | 0.83 | 0.74 | 0.89 | 1.09 | 3.54 | 1.44 | 2.26 | 1128 | 0 |
| Phage P1 dmt + 157aa (A1) | 0 | 0.66 | 0.75 | 0.77 | 1.13 | 3.72 | 0.73 | 1.66 | 1468 | 0 |
| Phage P1 dmt + 157aa (A1) | 1 | 0.66 | 0.74 | 0.77 | 1.14 | 3.73 | 1.07 | 1.92 | 1517 | 0 |
| Phage P1 dmt + 157aa (A1) | 2 | 0.65 | 0.73 | 0.76 | 1.16 | 3.71 | 1.09 | 1.86 | 1459 | 0 |
| Phage P1 dmt + 157aa (A1) | 3 | 0.64 | 0.72 | 0.76 | 1.17 | 3.69 | 1.29 | 2.08 | 1359 | 0 |
| Phage P1 dmt + 157aa (A1) | 4 | 0.65 | 0.73 | 0.74 | 1.18 | 3.62 | 0.81 | 1.56 | 1468 | 0 |
| A. soli (Arch 1, Bact.) | 0 | 0.65 | 0.69 | 0.79 | 1.12 | 4.04 | 2.25 | 3.87 | 867 | 0 |
| A. soli (Arch 1, Bact.) | 1 | 0.64 | 0.69 | 0.79 | 1.13 | 4.03 | 2.29 | 4.06 | 806 | 0 |
| A. soli (Arch 1, Bact.) | 2 | 0.65 | 0.69 | 0.78 | 1.13 | 4.06 | 2.41 | 4.14 | 862 | 0 |
| A. soli (Arch 1, Bact.) | 3 | 0.64 | 0.69 | 0.78 | 1.13 | 4.03 | 2.27 | 4.00 | 821 | 0 |
| A. soli (Arch 1, Bact.) | 4 | 0.63 | 0.67 | 0.76 | 1.14 | 4.05 | 2.76 | 4.27 | 829 | 0 |
| Nanobdellota (Arch 1, Arch.) | 0 | 0.64 | 0.64 | 0.81 | 1.06 | 3.96 | 7.23 | 14.23 | 953 | 0 |
| Nanobdellota (Arch 1, Arch.) | 1 | 0.63 | 0.63 | 0.79 | 1.08 | 3.94 | 6.92 | 13.18 | 765 | 0 |
| Nanobdellota (Arch 1, Arch.) | 2 | 0.63 | 0.63 | 0.79 | 1.05 | 3.95 | 6.00 | 12.46 | 882 | 0 |
| Nanobdellota (Arch 1, Arch.) | 3 | 0.61 | 0.62 | 0.77 | 1.07 | 3.83 | 6.82 | 13.48 | 872 | 0 |
| Nanobdellota (Arch 1, Arch.) | 4 | 0.64 | 0.63 | 0.76 | 1.03 | 3.83 | 6.50 | 12.34 | 997 | 0 |
| M.EaeI (Arch 2, pos. ctrl) | 0 | 0.84 | 0.81 | 0.95 | 0.93 | 3.75 | 2.21 | 3.21 | 1659 | 0 |
| M.EaeI (Arch 2, pos. ctrl) | 1 | 0.84 | 0.81 | 0.94 | 0.92 | 3.77 | 2.27 | 3.21 | 1644 | 0 |
| M.EaeI (Arch 2, pos. ctrl) | 2 | 0.84 | 0.81 | 0.94 | 0.92 | 3.76 | 2.88 | 3.76 | 1650 | 0 |
| M.EaeI (Arch 2, pos. ctrl) | 3 | 0.84 | 0.82 | 0.94 | 0.92 | 3.76 | 2.39 | 3.37 | 1665 | 0 |
| M.EaeI (Arch 2, pos. ctrl) | 4 | 0.84 | 0.82 | 0.92 | 0.91 | 3.74 | 2.49 | 3.45 | 1672 | 0 |
| M.HhaI + A. soli +1 (neg. ctrl) | 0 | 0.22 | 0.67 | 0.47 | 13.33 | 20.12 | 22.15 | 26.11 | 277 | 0 |
| M.HhaI + A. soli +1 (neg. ctrl) | 1 | 0.18 | 0.67 | 0.44 | 15.00 | 20.39 | 7.85 | 26.16 | 344 | 0 |
| M.HhaI + A. soli +1 (neg. ctrl) | 2 | 0.18 | 0.67 | 0.43 | 15.45 | 20.27 | 7.91 | 26.49 | 412 | 0 |
| M.HhaI + A. soli +1 (neg. ctrl) | 3 | 0.11 | 0.66 | 0.38 | 20.30 | 24.60 | 20.19 | 36.75 | 405 | 0 |
| M.HhaI + A. soli +1 (neg. ctrl) | 4 | 0.11 | 0.66 | 0.37 | 19.33 | 39.28 | 29.32 | 42.42 | 276 | 0 |

**Table S5b.** Homologous Motif IX R1–aromatic residue pairs, rigid-core alignment RMSD, internal CSLSDILE/KYFLS fold RMSD, and 5-model mean closest distances (Å) to the Motif IV catalytic cysteine (equivalent to Cys81 in 1MHT), SAH cofactor, and superimposed apo-docked 1MHT DNA. In *cis* `AF-A0A6N9NLZ4-F1`, the C-terminal core (residues 389–442) makes 85 C$\alpha$ ($< 8$ Å) and 655 heavy-atom ($< 4.5$ Å) contacts with the MTase domain (residues 1–365), while the full C-terminal extension (residues 366–485) makes 186 C$\alpha$ and 1151 heavy-atom contacts (minimum inter-domain PAE 1.0 Å).

| Complex | R1–Aromatic Pair | Chain A RMSD | Fold RMSD | to Cat. Cys (Å) | to SAH (Å) | to DNA C$\alpha$ / Heavy (Å) |
|---|---|---|---|---|---|---|
| AF-A0A6N9NLZ4-F1 (A3 *cis* ref) | R290–Y411 (*cis*) | 0.00 | 0.00 | 25.46 (Cys79) | 19.02 | 4.12 / 3.50 |
| Phage P1 dmt + 64aa (A1) | A:R385–B:F30 (*trans*) | 1.51 | 1.30 | 22.27 (Cys78) | 18.87 | 3.15 / 1.53 |
| Phage P1 dmt + 157aa (A1) | A:R385–B:F123 (*trans*) | 1.30 | 1.26 | 23.51 (Cys78) | 18.91 | 3.56 / 1.20 |
| A. soli (Arch 1, Bact.) | A:R339–B:F137 (*trans*) | 0.62 | 2.38 | 28.00 (Cys75) | 19.50 | 8.42 / 4.62 |
| Nanobdellota (Arch 1, Arch.) | A:R358–B:F126 (*trans*) | 0.60 | 11.15 | 27.65 (Cys106) | 19.51 | 6.10 / 3.93 |
| M.EaeI (Arch 2, pos. ctrl) | B:R152–B:F78 (intra-$\beta$) | 0.49 | 1.87 | 25.07 (Cys79) | 19.06 | 7.53 / 2.86 |
| M.HhaI + A. soli +1 (neg. ctrl) | A:R272–B:F137 (none) | 0.69 | 4.54 | 17.79 (Cys81) | 14.54 | 5.72 / 4.36 |

### Supplementary Note S1: Extended Technical Audits and Parameters

**1. Viral reference sequences and phage P1 *dmt* genomic coordinates.** In temperate *Streptococcus pneumoniae* bacteriophage MM1 (GenBank `AJ302074`, *orf13*/*orf14*), the Frame-0 methyltransferase is a continuous 385-aa Arch 1 polypeptide carrying canonical Motif IX (`RKLTPRECWRLQ`) and Motif X intact in Frame 0. In *Escherichia* bacteriophage P1 (GenBank `AF234172`: 66,412–68,676, + strand; Swiss-Prot `DAM_BPP1` / `Q71TL0`), the 754-aa *dmt* gene encodes an N-terminal C5-MTase (residues 1–473; active-site Cys78, Motif IX R385) fused to a C-terminal Dam N6-adenine methyltransferase (residues 485–754). Its embedded 163-codon stop-free +1 ORF spans `AF234172` nucleotides 66,710–67,201 (*dmt* nucleotides 299–790; core motif `CLLSQVLE...QRYFLS`) and carries two internal in-frame `ATG` codons preceded by canonical `GGAG` Shine–Dalgarno motifs: one at `AF234172` nt 66,728 (7-nt spacer; 157-aa product) and one at nt 67,007 (8-nt spacer; 64-aa microprotein core).

**2. Locked third-base positions in low-GC Arch 1 FPCQ loci.** Across all 10 strictly low-GC (GC3 $\leq 0.38$) homology-verified Arch 1 FPCQ loci spanning bacteria and DPANN archaea (`GCA_017608045.1`, `GCA_022072025.1`, `GCA_005848555.1`, `GCA_016699755.1`, `GCA_900086705.1`, `GCA_002355375.1`, `GCA_033880585.1`, `GCA_963663305.1`, `GCA_016699515.1`, `GCA_000620305.1`), six positions within the L-S-D-I-L-E block and the lysine of KYFLS—positions $+89$, $+91$, $+92$, $+93$, $+94$, and $+100$ relative to Motif IV PCQ—show 100% (10/10) Frame-0 third-base identity despite amino-acid turnover in Frame 0.

**3. Phylogenetic dataset composition and likelihood summary.** Tree 1 (Frame-0 catalytic core, Motifs I–VIII; 185 trimmed MAFFT L-INS-i columns; IQ-TREE 2 `Q.pfam+R6`, $\ln L = -22,815.88$) comprises 97 unique taxa: 29 Arch 1 FPCQ, 17 Arch 1 TPCQ (including phage P1 *dmt* `AF234172` without Swiss-Prot duplication and all four DNA-verified UniProt bacterial TPCQ entries in Table S3b), 9 Arch 1 SPCQ/SPCT, 1 *Bacillota* SPCQ split-TRD/IX/X taxon (`GCA_035934735.1` / `SplitTRD_SPCQ_Baci_34735`), 3 canonical Arch 2, 7 Arch 3, 28 +1-less bacterial and phage controls (6 bacterial and 22 phage), 1 archaeal +1-less control (`M.MthTI`), and 2 eukaryotic outgroups (human `DNMT1` `P26358` and `TRDMT1` `O14717`). The 96-taxon sensitivity tree excluding long-branch taxon `A1_SPCT_Baci_10645` (bl = 3.46) converged at $\ln L = -22,351.72$ under `Q.pfam+R6`. In the joint AU topology test (`-z`, Table S4b), IQ-TREE 2 evaluates all five candidate topologies under a single shared set of `Q.pfam+R6` FreeRate parameters (yielding unconstrained $\ln L = -22,819.94$). Tree 2 (CSLSDILE/KYFLS domain; 77 trimmed columns; `VT+G4`, $\ln L = -7,228.84$) comprises 67 taxa sharing 66 identical taxa with Tree 1 plus the non-shared *Paenibacillus* Arch 2 $\beta$ subunit `A0A1I2CIH5` (bl = 2.16).

**4. Rigid-core Kabsch superposition and homologous-register docking windows.** All 3D comparisons against *cis* `AF-A0A6N9NLZ4-F1` and M.HhaI–DNA–SAH (`1MHT`) superimposed Chain A via Kabsch SVD strictly over rigid Rossmann-core anchors: Motif IV $[-4.. + 1]$ (explicitly excluding the mobile base-flipping loop M4$[+2.. + 8]$, which shifts $\sim 27$ Å upon DNA binding), Motif VI $[-3.. + 6]$, Motif VIII $[-3.. + 8]$, Motif IX $[0.. + 9]$ where matching consensus, and Motif X $[-1.. + 6]$ (46 C$\alpha$ atoms; 1MHT-to-A0A6N9NLZ4 core RMSD = 0.84 Å). Unaligned *trans*-versus-*cis* COM distances and backbone docking RMSDs were computed in homologous register across both the $[-6.. + 7]$ [C/G]SLSDILE block anchored at `G395` and the KYFLS/KFYLS C-terminal block anchored at `K409` to accommodate the 5- versus 6-aa inter-motif linker.
